# Epigenetic CBP-p300 paralog asymmetry governs stem-like T cell fate and anti-tumour immunity

**DOI:** 10.64898/2026.12.04.771471

**Authors:** Lizzy Pijpers, Dáire Gannon, Aleen Al Halawani, Johannes Wichmann, Tirta M. Djajawi, Izabela Todorovski, Chloe A. N. Gerak, Amanda Light, Joe Zhu, Simone Nüssing, Jack D. Chan, Junyun Lai, Jasmine Li, Gabrielle White, Andrew J Kueh, Dane Newman, Peter Fraser, Magdalena Nakova, Attila Horvath, Maede Salehi, Akash Srivaths, Hamish W. King, Rory Bowden, Rebecca Feltham, Marco J. Herold, Ian A. Parish, Paul A. Beavis, Phillip K. Darcy, Paul J. Neeson, Edwin D. Hawkins, Conor J. Kearney, Stephin J. Vervoort, Ricky W. Johnstone

## Abstract

Adoptive T cell therapies can induce durable cancer regression in certain hematological malignancies, but their efficacy is often limited by poor persistence and T cell exhaustion. We identified non-redundant roles for the paralogous acetyltransferases CBP and p300 in regulating CD8+ T cell fate. Endogenous degron models and integrated transcriptomic and epigenetic profiling demonstrated that selective CBP depletion promoted T cell stemness, destabilized effector- and exhaustion-associated chromatin states, and preserved memory-associated programs. A CBP-selective PROTAC phenocopied these effects, supporting CBP as the principal paralog controlling this differentiation program. Transient CBP perturbation during ex vivo activation enhanced T cell persistence and anti-tumour activity across multiple tumour models, including CAR T cell therapies. Together, these findings reveal a non-redundant role for CBP in regulating T cell differentiation and anti-tumour immunity.

## INTRODUCTION

Activated CD8^+^ T cells undergo extensive transcriptional and epigenetic remodelling as they differentiate into effector, memory, and exhausted states (*1, 2*). Chronic antigen exposure within tumour microenvironments drives terminal T cell exhaustion characterised by sustained immune checkpoint expression, impaired effector function, and reduced proliferative potential (*3, 4*). T cell dysfunction limits anti-tumour immunity and remains a major barrier to effective cancer immunotherapy including chimeric antigen receptor (CAR) T cell therapy (*3*) (*5*). Stem-like T cell states retain enhanced self-renewal, persistence, and proliferative capacity, enabling sustained anti-tumour responses and improved recall upon antigen re-encounter (*6*). Selective enforcement of these differentiation states through pharmacological targeting of epigenetic regulators has emerged as an attractive strategy to manipulate T cell differentiation and improve anti-tumour immunity (*7, 8*). However, epigenetic regulators are often essential for T cell viability and expansion, and their inhibition can have collateral effects on other immune subsets, eliciting toxicity that can constrain clinical translation (*9*).

Paralogous genes derived through gene duplication events are prevalent throughout the genome and encode proteins that frequently retain partially overlapping activities (*10*). This functional redundancy can buffer against deleterious effects of loss-of-function mutations (*11–15*). However, paralogues can be functionally asymmetric and acquire non-redundant and context-specific activities through divergent protein interactions, chromatin occupancy, and regulatory functions. Indeed, it was recently demonstrated that functional asymmetry between STAT5A and STAT5B can affect CD8+ T cell differentiation (*16*).Whether this type of asymmetry can be therapeutically exploited to selectively reprogram immune cell fate decisions without broadly disrupting cellular homeostasis remains unknown.

CBP (CREB-binding protein, encoded by *CREBBP*) and p300 (encoded by *EP300*) are paralogous transcriptional co-activators and histone acetyltransferases with well-characterised overlapping functions and interchangeable interactions (*17*). Compound heterozygosity, as well as complete loss of either paralog, causes embryonic lethality, underscoring that paralog essentiality is bounded by dosage effects. Despite this, clear asymmetries between these paralogues have been demonstrated in individual knockout mouse models (*18*). Distinct functions have also been reported during T cell development in the thymus, however, paralog-specific roles in steady state immune responses remain largely undefined. These observations point towards p300 and CBP performing both overlapping and distinct roles in both development and immunity (*19–21*).

Using epigenetic chemical screening, endogenous degron-tagged mouse models, a CBP-selective proteolysis targeting chimera (PROTAC), and integrated transcriptomic and epigenomic profiling, we identify a unique role for CBP in enforcing effector differentiation during T cell activation.

Selective CBP depletion promoted stem-like T cell states, whereas p300 activity was required to maintain stem-like transcriptional programs. Genomic regions that lost acetylation when CBP was specifically depleted were enriched for ETS and STAT family motifs, and independent knockout of STAT1, but not STAT3, similarly promoted stem-like differentiation thus identifying a CBP-STAT1 axis regulating effector T cell commitment. Finally, targeting CBP transiently enhanced T cell persistence in vivo and adoptive T cell-mediated anti-tumour efficacy including CAR T cell therapies. These findings identify therapeutically exploitable paralog asymmetry as a mechanism to selectively reprogram T cell fate and improve cancer immunotherapy.

## RESULTS

### CBP restrains stem-like CD8+ T cell differentiation

To identify epigenetic regulators that control CD8+ T cell differentiation that could be therapeutically exploited to enhance durable anti-tumour immunity, the screening platform termed Multiplexed Analysis of Cells (MACseq) was employed, integrating high-throughput transcriptomic profiling with flow cytometry-based phenotypic analysis (*22–24*). Primary murine CD8+ T cells were activated in the presence of a curated compound library targeting epigenetic enzymes and regulatory proteins and RNA expression was analysed 96 hours (96h) following activation (**Fig 1a**). RNA expression profiles of cells treated with compounds targeting related epigenetic proteins and pathways clustered together indicating strong concordance between mechanism of action, transcriptional state, and cellular phenotype (**Fig1b, Fig. S1a**). Flow cytometry was used in parallel to quantify central memory (CD44+CD62L+) and effector-memory (CD44+CD62L^-^) T cell phenotypes across all perturbations. To generate reference transcriptional programs for these phenotypic states, memory and effector T cell populations were isolated and subjected to MACseq, enabling compound-treated cells to be ranked according to memory and effector differentiation signatures under comparative experimental conditions (**Fig 1c**).

**Figure 1:**
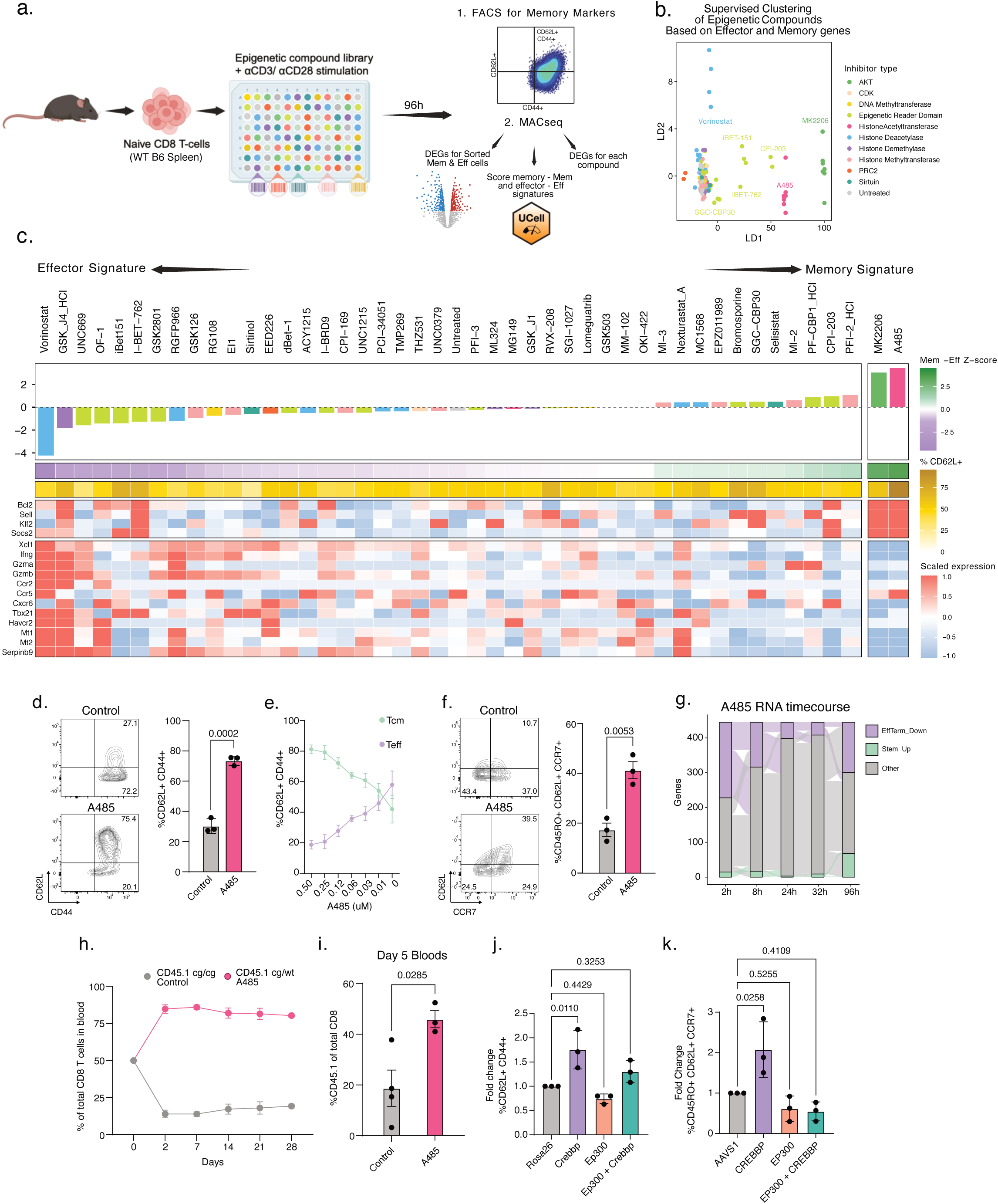
CBP/p300 catalytic inhibitor A485 enriches for stem-like CD8^+^ T cells. **A)** Schematic overview of MACseq experimental procedure. **B)** Linear Discriminant Analysis (LDA) of drug-treated CD8+ T cells on VST-normalised, batch-corrected of memory and effector signature genes (top 500 DEGs per sorted population, negbinom test). ColorColor: inhibitor class. **C)** Heatmap of epigenetic compound effects on T cell differentiation at 96hr. Treatments ordered by mean memory minus effector UCell z-score difference (bar chart). Color scales: Mem-Eff Z-score difference (top) and mean %CD62L^+^ (yellow). Labels: select memory and effector genes. **D)** CD62L/CD44 flow cytometry (left). Percentage CD44^+^CD62L^+^ mouse CD8+ T cells-/+ 0.5µM of A485 (right; *n=3*). Mean ± SEM, unpaired two-tailed T test. **E)** Percentage of T_CM_ (CD44^+^CD62L^+^) and T_EM_ (CD44^+^CD62L^-^) in+ murine CD8+ T cell cultures with dose titration of A485.cells. Mean ± SD. **F)** CD62L/CCR7 flow cytometry gated on CD45RO+ (left). Percentage CD45RO+ CD62L+ CCR7+ human CD8+ T cells-/+ 0.5uM of A485 (right*; n=3*). Mean ± SEM; unpaired two-tailed t-test. **G)** Alluvial plot of A485-induced transcriptional changes across RNA-seq time course (2, 8, 24, 32, 96h vs DMSO). Genes classified by reference signatures (Table S1 and S2). Green: Stem_up; Purple: EffTerm_Down; Grey: other.FigS3d adj.P < 0.05. **H)** Percentage CD45.1 CD8+ T cells of control and A485 pre-treated T cells at time points indicated (*n=6* mice per group). Represented as mean ± SD. **I)** CD45.1 CD8+ T cells of control and A485 pre-treated T cells at day 5 post Listeria-ova inoculation (*n=4* control mice, *n=3* A485 pre-treated mice). Pooled data are represented as mean ± SEM, P value calculated by unpaired two-tailed T test. **J)** Percentage CD44^+^CD62L^++^ mouse CD8^+^ T cells. Each dot represents an average of individual experiments (*n=3*). Mean ± SD; one-way ANOVA, Dunnett’s test vs Rosa26 control. **K)** Percentage CD45RO^+^CD62L^+^CCR7^++^ human CD8+ T. Each dot represents an individual donor (*n=3*). Mean ± SD; one-way ANOVA, Dunnett’s test vs AAVS1 control.

The AKT inhibitor MK2206, previously demonstrated to modulate CD8+ T cell differentiation (*25*) was included as a positive control. In addition to MK2206, A485, a catalytic inhibitor targeting the acetyltransferase domains of CBP and p300 (*26*) induced central memory T cell differentiation (**Fig 1c, FigS1b**). A485-treated cells were enriched for stem-like transcriptional programs, including increased expression of *Sell, Klf2, Id3,* and *Bcl2*, while effector-associated genes, including *Ifng, Gzmb, Tnf,* and *Havcr2*, were suppressed (**Fig 1c, FigS1b**). In contrast, the deacetylase inhibitor Vorinostat drove T cells towards a more effector-like transcriptional state (**Fig 1c, FigS1b**). Phenotypically, A485 treatment significantly increased the proportion of CD44+CD62L+ T cells while reducing CD44+CD62L^-^ populations (**Fig1d-e**). This was also recapitulated in human T cells, where A485 treatment increased the proportion of CD45RO+CCR7+CD62L+ central memory T cells (**Fig1f**). Longitudinal transcriptional profiling over 96h demonstrated progressive enrichment of memory-associated gene programs accompanied by suppression of effector differentiation signatures following A485 treatment (**Fig1g**).

A485-induced central memory T cell states seen in vitro translated into enhanced persistence in vivo, as transplanted A485-treated T cells outcompeted control cells in the peripheral blood for at least 28 days following transfer, indicating enhanced long-term persistence (**Fig1h, FigS1c**). Recall responses in retransplanted secondary recipient mice challenged with ovalbumin-expressing *Listeria monocytogenes* showed A485-treated cells underwent enhanced secondary expansion in the peripheral blood while splenic populations were unaffected (**Fig1i, FigS1d**). Importantly, both control and A485-treated cells retained the capacity to produce IFNγ and TNFα following antigen restimulation (**FigS1e**), demonstrating preservation of effector competence despite enhanced memory differentiation. Together, these findings establish that transient CBP/p300 acetyltransferase inhibition promotes the generation of durable and functional stem-like CD8+ T cell states.

Although A485 inhibits both CBP and p300, it has been shown to have 4-5-fold greater activity towards CBP (*26*). To determine whether selective targeting of either paralog was sufficient to promote stem-like differentiation, CRISPR/Cas9 ribonucleoprotein-mediated deletion of either paralog was performed in naive primary mouse and human CD8+ T cells. Selective targeting of CBP, but not p300, significantly skewed T cells towards a memory phenotype in both mouse and human contexts (**Fig1j-k, FigS1f-g**). These findings identify CBP as a regulator of effector T cell commitment and suggest that paralog asymmetry between CBP and p300 may be therapeutically exploitable to selectively reshape T cell fate.

### Paralog asymmetry between CBP and p300 controls T cell differentiation

To enable acute and paralog-selective depletion of CBP or p300, mouse models were generated with endogenous *Crebbp* or *Ep300* fused to a C-terminal FKBP12^F36V^ degron tag, producing homozygous CBP-FKBP and p300-FKBP mice (**Fig 2a**). dTAGv1 treatment induced rapid and selective degradation of the respective paralog in activated CD8+ T cells (**Fig 2b**) without significantly altering proliferation or viability (**FigS2a-b**). Acute CBP degradation selectively increased the proportion of CD44+CD62L+ central memory T cells, whereas p300 degradation had minimal phenotypic impact (**Fig 2c**). A485 add-in and washout experiments identified a critical window at 48h post-T cell activation for acetyltransferase mediated regulation of central memory T cell fate acquisition (**FigS2c**). Consistent with this, transient CBP degradation during this 48h window was sufficient to sustain central memory T cell enrichment following washout of dTAGv1 (**FigS2d**). To define the transcriptional basis of this phenotypic bias, 3’ RNA-seq was performed in CBP-FKBP and p300-FKBP CD8+ T cells treated with dTAGv1 at 48h, with A485-treated wildtype (WT) cells included as a pharmacological reference (**Fig 2d**). CBP degradation recapitulated many of the transcriptional effects of A485 treatment (**Fig 2d, FigS3a**), inducing a stem-like program (**Fig 2e)** marked by increased expression of *Tcf7, Lef1*, and *Bach2* (**FigS3c**) and reduced expression of effector-associated genes including *Gzmb*, *Prf1*, *Xcl1*, *Xbp1,* and *Cst7* (**FigS3c**). Both CBP degradation and A485 treatment enriched for naive and central memory transcriptional states while suppressing terminal differentiation programs (**Fig 2e-f**). p300 showed an opposite enrichment pattern for these signatures **(Fig 2e-f)**. The time-dependent effect of CBP degradation on the transcriptional landscape of activated T cells showed that the memory, naive and exhausted progenitor associated programs were progressively enriched (**Fig 2g, FigS3d-e**) while effector and terminal exhaustion programs were suppressed (**FigS3d-e**). Transcription factor programs associated with naive and progenitor exhausted (Tpex) T cell states preceded the emergence of TexProg-associated signatures by 96h post-CBP degradation (**FigS3e**). A comparable pattern was observed in A485 treated cells (**FigS3f**). Together, our profiling defines a non-classical memory state, carrying features of naive/stem-like self-renewal programs alongside progenitor exhausted ones, a state that is referred herein as stem-like.

**Figure 2:**
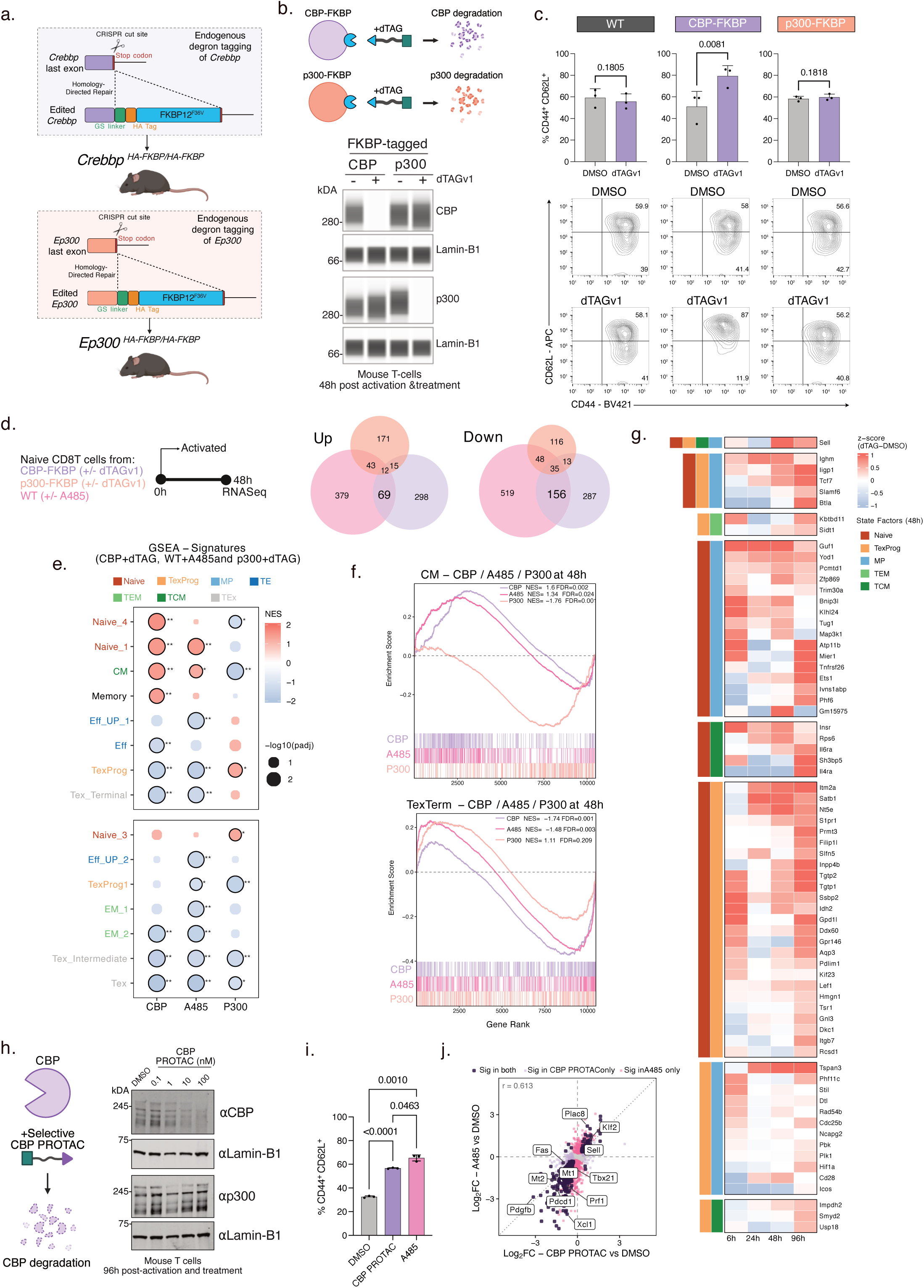
Selective degradation of CBP, but not p300, enriches for a stem-like transcriptional state. **A)** Schematic of endogenously degron-tagged mouse models. **B)** Schematic of dTAG-mediated degradation (top). Immunoassay (SimpleWestern^TM^) of lysates from CBP-FKBP and P300-FKBP CD8+ T cells activated and treated with DMSO or dTAGv1 (500nM), 48h; representative of *n=2,* bottom. **C)** Percentage of CD44^+^CD62L^+^ CD8^+^ T cells (top). Each dot represents an individual mouse (*n*=3). Mean ± SD; paired t-test. Representative flow cytometry results (bottom). **D)** 3’RNA-seq venn diagram of significantly up and downregulated genes across CBP-dTAGv1, P300-dTAGv1 (500nM) and A485 (1µM) treatments (each vs matched DMSO; 48h). **E)** GSEA bubble plot across CBP-dTAGv1, A485, and p300-dTAGv1. Signatures filtered into shared (same direction, |NES| > 1 in at least one) or antagonistic (concordant in CBP-dTAGv1 and A485, opposite in p300-dTAGv1, |p300 NES| > 0.5). Black outline FDR < 0.05; * FDR < 0.05, ** FDR < 0.01, *** FDR < 0.001. **F)** Barcode plots TCM_Milnermilner (CM) and Beltra_TexTerm (Tex_Terminal). Enrichment Genes ranked by t-statistic (treated vs DMSO). **G)** Heatmap of genes shared across memory and exhausted progenitor states (Table S2), significantly upregulated in CBP-dTAGV1 at 48h or 96h (Adj.P < 0.05). **H)** Schematic of selective CBP PROTAC (left). Immunoblots of lysates from WT C57BL/6-derived CD8++ T cellscell activated and treated with DMSO or a dose curve of the selective CBP PROTAC for 96h (right, representative of *n*=2). **I)** Percentage of CD44^+^CD62L^+^ CD8+ T cells treated with DMSO, CBP PROTAC (100 nM), or A485 (0.5 uM) for 96h. Each dot represents an individual mouse (*n=3*). Mean ± SD; repeated measures one-way ANOVA, Tukey’s test. **J)** Per gene 3’RNA-seq log2FC scatter: CBP PROTAC vs A485. Pearson r indicated (top left). Colored by significance (Adj.P < 0.05).

To confirm whether selective CBP loss drives the stem-like program, activated murine CD8+ T cells were treated with a pharmacological CBP-PROTAC that demonstrated CBP depletion while sparing p300 (**Fig 2h**). PROTAC-mediated degradation of CBP significantly increased the proportion of central memory T cells, comparable to A485 treatment (**Fig 2i**), and induced robust upregulation of *Sell*, *Plac8,* and *Klf2* while suppressing *Pdcd1*, *Prf1,* and *Xcl1* (**Fig 2j**). Consistently, Tpex-associated signatures were enriched (**FigS3g**). These findings demonstrate functionally asymmetric roles for CBP and p300 during CD8+ T cell activation, with CBP acting as a non-redundant restraint on stem-like fate.

### Selective CBP loss reveals asymmetric paralog dependency across the chromatin landscape

To determine if paralog asymmetry between CBP and p300 in T cells emerged from divergent global activity on chromatin, global H3K27ac levels in mouse T cells during activation was initially assessed by flow cytometry. Naive T cells showed global hyperacetylation of H3K27 over 96h post activation that was modestly suppressed by A485 at early timepoints and recovered by 96h (**FigS4a**). Dynamic changes of the p300/CBP catalysed marks, H3K27ac and H2BK20ac during CD8+ T cell activation was next assessed following degradation of either CBP or p300. Consistent with their redundant roles, degradation of either CBP or p300 only led to a modest reduction of H3K27ac and H2BK20ac by immunoblot (**Fig3a**). Quantitative analysis of H3K27ac and H2BK20ac by CUT&TAG demonstrated an approximate global loss of ∼40% after 24h of degradation of either CBP (**Fig3b)** or p300 (**Fig3b, FigS4b)**, recovering to 30% at 48h. An extended time course revealed progressive recovery of H3K27ac levels over 96h approaching those of vehicle treated T cells despite the continued loss of CBP (**FigS4c**), highlighting that reciprocal paralog compensation safeguards the epigenome from global alterations.

As loss of either p300 or CBP similarly decreased overall acetylation levels, this alone cannot explain the observed phenotypic and transcriptional divergence in T cells seen following specific loss of CBP. To identify locus specific effects of CBP perturbation, the H3K27ac regions that were relatively more or less sensitive to CBP-degradation were assessed. Importantly, H3K27ac regions sensitive to p300 loss were assessed, but given the absence of an overt T cell phenotype following p300-degradation, the primary use of this dataset was to categorise and isolate the unique aspects of the CBP-specific response. Viewed from the CBP perspective, H3K27ac loci were classified as Class I: uniquely dependent on CBP (CBP-dependent ∼4000 sites); Class II: selectively maintained by p300 in the absence of CBP (p300-maintained ∼4000 sites) through compensation; and Class III: co-dependent regions (∼20,000 sites) that reflect the majority of sites and respond similarly following perturbation of either paralog (**Fig 3c**). Representative tracks at *Pdgfb* and *Tcf7* illustrate locus-specific dynamics at CBP-dependent (Class I) and p300-maintained loci (Class II), respectively (**Fig3d**). In line with observations that p300 predominantly functions at enhancers [25, 26], Class II loci showed a profound bias towards enhancer-associated regions whereas CBP-dependent Class I sites had a strong enrichment for promoter-associated sites, providing the first evidence of genomic asymmetry in our systems (**Fig3e**). In line with their classification, H3K27ac at Class II sites did not erode with time upon CBP loss owing to their maintenance by p300, whereas Class I & III sites showed slow and gradual compensation only recovering at late time points (**Fig3f**). H2BK20ac sites were more sensitive to acute perturbation (**Fig3f**), consistent with recent observations (*27*) demonstrating faster recovery at Class II sites compared to other classes. Class II enhancer sites also displayed elevated H3K4me1 levels (**Fig3f**), a marker of active and poised enhancers (*28*). These chromatin dynamics were also reflected at the transcriptional level, with RNAPII pSer2 occupancy and RNA-seq following the same broad pattern (**FigS4d**). Consistent with transcriptional data, H3K27ac regions responsive to either A485 or CBP-dTAGv1 showed significant directional concordance (**FigS4e**), Indicating that the chromatin effects of A485 in this context are largely attributable to inhibition of CBP catalytic activity, A485 primarily acts through CBP. These classification efforts uncovered widespread asymmetries between CBP-dependent (Class I) and p300-maintained sites (Class II) on the chromatin level, in promoter-enhancer balance, transcriptional activity, and recovery kinetics.

**Figure 3:**
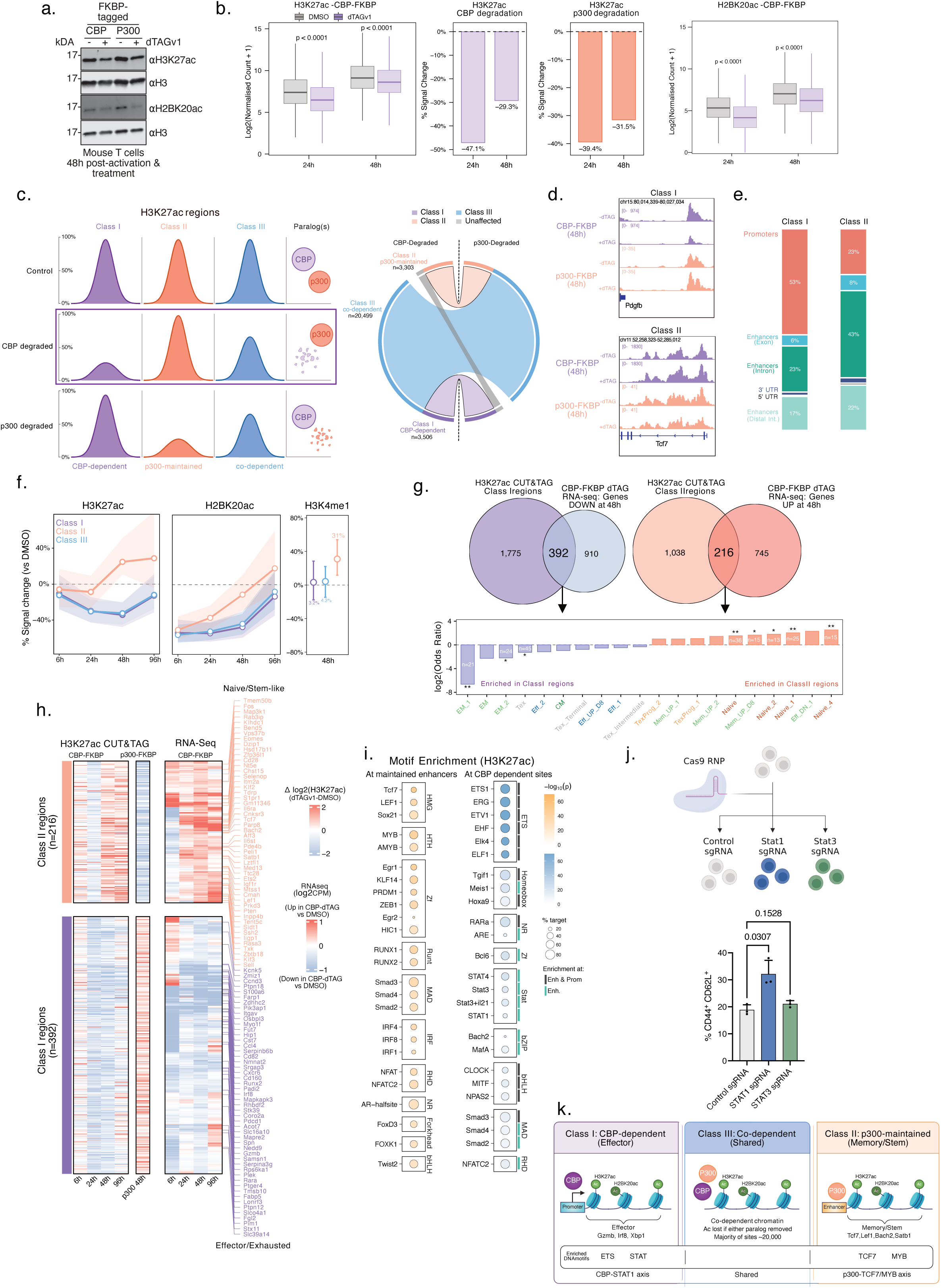
Selective degradation of CBP and p300 reveals asymmetry in the regions of chromatin acetylated by each paralog. **A)** Immunoblots of lysates from CBP-FKBP and p300-FKBP CD8+ T cell activated and treated with DMSO or dTAGv1(500nM) for 48h; representative of *n*=2. **B)** CUT&TAG for H3K27ac and H2BK20ac at 24h and 48h after CBP degradation (dTAGv1 vs DMSO). Bar charts show median H3K27ac percentage change for CBP and p300 degradation. Wilcoxon signed-rank test on per-region medians, BH-corrected; P < 0.05, |r| ≥≥ 0.3. **C)** Schematic of H3K27ac region classes (left). Chord diagram of overlaps between region sets at 48h, Arch width, set size; ribbon width, shared regions (right). **D)** IGV track examples of Class I and Class II regions. **E)** Genomic feature annotation per region set (ChIPseeker (TSS +/-2kb, mm10). **F)** H3K27ac and H2BK20ac kinetics across CBP degradation (6, 24, 48, 96h) for three region groups. H3K4me1 (enhancer restricted; 48h). Lines show the median; shading IQR. **G)** Overlap between Class I region genes and downregulated DEGs with CBP degradation in CBP-FKBP 3’RNA-seq, and Class II region genes and upregulated DEGs (48h, FDR < 0.05; nearest TSS). Bar chart, log2 (odds ratio) Fisher’s exact tests against curated T cell signatures (BH-corrected). **H)** Heatmaps of intersected genes from (g). Left: CUT&TAG H3K27ac Δlog2(norm + 1) across CBP-FKBP time course and p300-FKBP at 48h (dTAGv1, 500nM) (one peak per gene, largest |ΔFC|. Right: RNA-seq Δlog2CPM; rows clustered by RNA-seq. Labels coloured by Fisher-significant signatures in panel (g). **I)** HOMER motif enrichment at regions with greatest H3K27ac levels (Q5, enhancers only, enhancer-universe background) or greatest loss (Q1, all regions, universe minus query background) after CBP degradation, intersected with ATAC-seq summits. For acutely lost sites, enhancer or promoter enrichment is indicated. Dot size, % targetstargets; colour,-log10(*P).* Motifs filtered to ≥ 10% target frequency, foreground:background ratio > 1, FDR ≤ 0.01. **J)** CD44^+^CD62L^+^ CD8+ T cells after CRISPR-Cas9 targeting Stat1 or Stat3 (day 4, *n*=3). Mean ± SD; repeated measures one-way ANOVA, Dunnett’s test. **K)** Schematic of asymmetric histone acetylation mediated by CBP and p300.

To assess more gene-specific regulation by p300 and/or CBP, association of Class I, II, and III sites with their nearest genes revealed that p300-maintained regions (Class II) were largely non-overlapping with CBP-regulated genes and strongly enriched for T cell activation and differentiation processes (**FigS4f-g**). In contrast, CBP-dependent regions (Class I) were strongly enriched for genes involved in fundamental cellular processes such as metabolism and cell signalling (**FigS4g**). Intersection of the genomic data with transcriptional responses (**Fig3g**) revealed that regions with selective loss (Class I) or maintenance (Class II) showed a strong enrichment for concordant transcriptional changes (**Fig3g, FigS4h**), thus underscoring that region-specific acetylation dynamics govern gene-expression changes upon CBP depletion. Genes at Class I regions that were transcriptionally downregulated, and genes in Class II region that were upregulated upon CBP degradation (48h, FDR < 0.05), were tested for enrichment against curated T cell state signatures. Class I associated genes were enriched for effector memory, effector, and terminal exhaustion signatures, while Class II-associated genes were enriched for naive, memory and exhausted progenitor signatures, respectively (**Fig3g**). Indeed, the Class I category comprises genes associated with effector and exhaustion programs including *Gzmb*, *Cst7, Irf8*, and *Pdcd1* (**Fig3h**). In contrast, Class II contained classical genes associated naive, memory, and progenitor exhausted T cell states such as *Lef1*, *Sell*, *Tcf7*, *Satb1,* and *Bach2* (**Fig3h**).

Motif analysis was performed to determine whether the asymmetric activity across the genome was enriched for particular transcription factors (TFs) (**Fig3i, FigS5a**). Motifs at enhancers underlying regions refractory to CBP depletion (Class II) were enriched for TFs associated with stem-like CD8+ T cell states such as TCF7 and MYB, which have been shown to sustain long-term immunity and were also elevated transcriptionally (*29, 30*). In contrast, CBP-dependent regions (Class I) were enriched for motifs associated with ETS and STAT transcription factors, which have been described to control T effector cell differentiation (*31*). In line with this, STAT1 motifs within CBP-dependent enhancers were associated with *Prdm1* (Blimp-1), which was downregulated transcriptionally following CBP depletion and is a key driver of terminal effector fates in T cells (**FigS5b**) (*32*). Characterisation of the CBP interactome in primary mouse T cells by immunoprecipitation-mass spectrometry (IP-MS) confirmed STAT1 as an interacting TF (**FigS5c**). To determine whether STAT family members contribute to the phenotype observed following CBP perturbation, STAT1 and STAT3 were independently knocked out in primary murine CD8+ T cells. Only STAT1 loss phenocopied CBP depletion, increasing the proportion of stem-like T cells (**Fig3j, FigS5d-f**).

Taken together, our data demonstrate that CBP/p300 activities are unevenly distributed across the genome, and it is this asymmetry that upon CBP loss that redirects the transcriptional output in T cells towards a stem-like differentiation program (**Fig 3k**).

### Transient pharmacological inhibition of CBP/p300 enhances T cell persistence and anti-tumour efficacy

To determine if transient A485 treatment during ex vivo T cell activation could enhance anti-tumour immunity following adoptive transfer, mice bearing established B16F10-OVA melanomas were treated with control or A485 pre-treated OT-I CD8+ T cells (**Fig4a**). While control OT-I cells mediated only temporary tumour suppression followed by progressive outgrowth, A485 pre-treated T cells induced sustained tumour control, increasing overall survival (**Fig4a**). The enhanced tumour control reflected altered T cell persistence in vivo. At day 17, A485 pre-treated OT-I cells were significantly enriched within the spleen but not the tumour (**Fig4b, top row**). However, by day 24, A485 pre-treated cells were increased within tumours relative to control OT-I cells, despite comparable splenic frequencies (**Fig4b, bottom row**). Tumour-infiltrating A485-treated cells also retained increased proportions of CD62L+TCF1+ cells, consistent with preservation of a less differentiated and memory-associated phenotype within the tumour microenvironment. In hHer2 transgenic mice bearing E0771-HER2 Her2 mammary tumours, A485 pre-treated anti-hHer2 CAR T cells mediated significantly improved tumour control relative to control CAR T cells (**Fig4c and FigS6a**).

To evaluate this in a human CAR T cell model, we applied this approach to Lewis Y-targeting CAR T cells, which are currently being evaluated in a Phase I clinical trial (NCT03851146). Lewis Y-specific CAR T cells generated from healthy human peripheral blood mononuclear cells were evaluated in NSG mice bearing established OVCAR3-LeY+ tumours. Consistent with the other models, transient A485 pre-treatment significantly enhanced the anti-tumour activity of the CAR T cells (**Fig4d and FigS6b**). Together, these findings demonstrate that transient pharmacological perturbation of CBP-dependent histone acetyltransferase activity durably enhances anti-tumour T cell immunity across multiple adoptive cell therapy models.

## DISCUSSION

We identify functionally asymmetric roles for CBP and p300 in CD8+ T cell differentiation and demonstrate that this asymmetry can be therapeutically exploited to enhance anti-tumour immunity (**Fig 4e**). Although CBP and p300 are generally considered functionally redundant acetyltransferases (*33*), selective disruption of CBP alone redirects T cells toward a stem-like state, while in vivo persistence and anti-tumour activity were enhanced following adoptive transfer of T cells treated with A485, a catalytic inhibitor with a preference for CBP inhibition. These findings establish p300/CBP paralog asymmetry as a mechanism regulating T cell fate and demonstrate that selective targeting of non-redundant paralog functions can reshape cellular identity without broadly disrupting homeostasis. This stands in contrast to previous epigenetic approaches to T cell reprogramming which have relied on genetic ablation of chromatin regulators such as *Dnmt3a*, *Tet2,* or *Asxl1*; strategies that, while effective, are not amenable to transient pharmacological intervention (*34*). Therapeutic targeting of paralogues has largely focused on synthetic lethal interactions in cancer (*35, 36*), however our data supports a distinct framework in which non-redundant paralog functions can instead be exploited to selectively reshape cell fate and enhance immunotherapy (**Fig 4e**).

**Figure 4:**
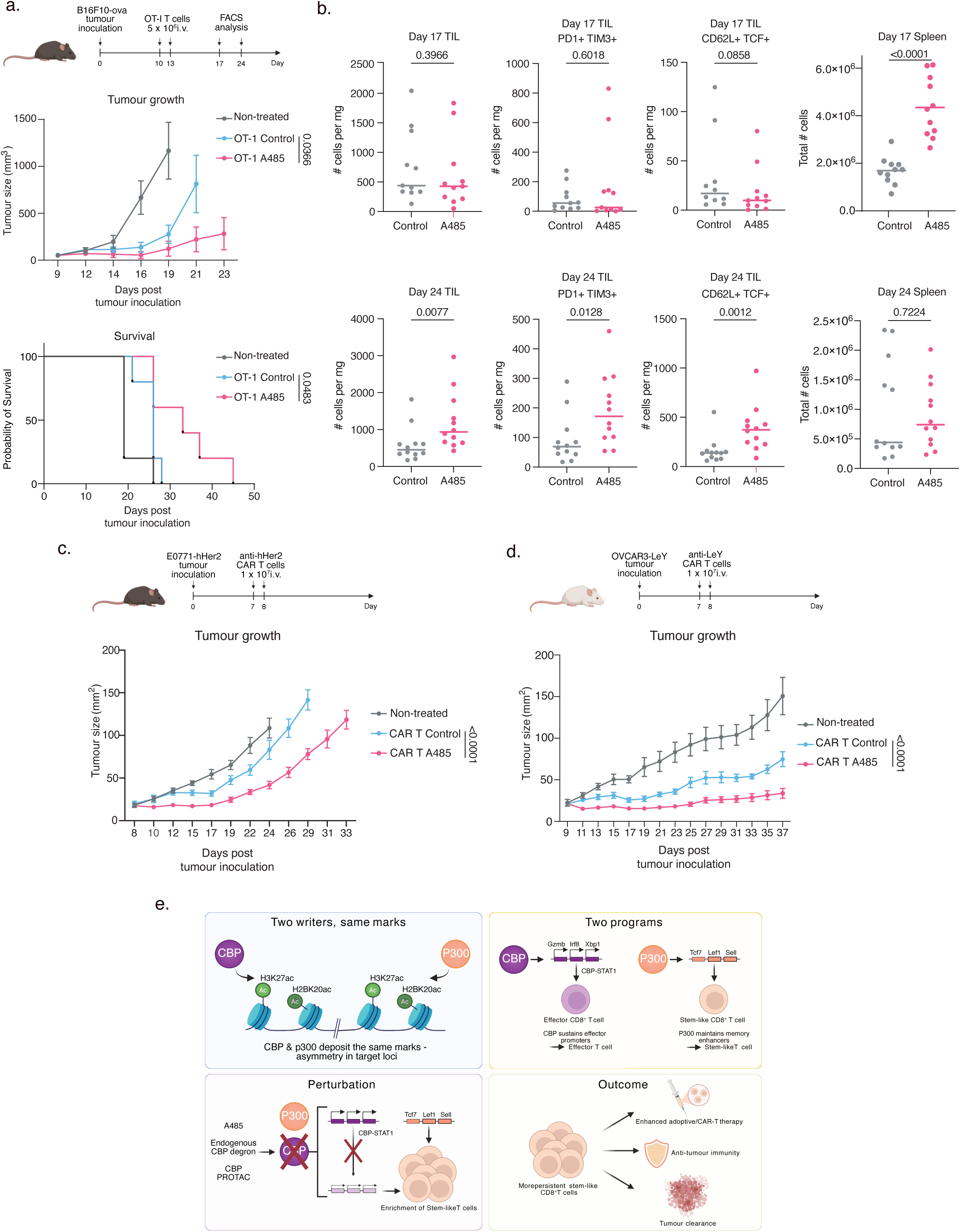
Transient pharmacological inhibition of CBP/p300 enhances T cell persistence and anti-tumour efficacy. **A)** Schematic for in vivo experiment (top). B16F10-OVA tumour growth represented as mean tumour size (middle) of n = 5 (control), n = 6 (A485 pre-treated), and n = 5 (untreated.). Data represented as mean ± SEM, P value was calculated using a mixed-effects model including time, treatment group (column), and their interaction (time × column). Kaplan-Meier graph of overall survival (bottom). Statistical analysis was performed using the log rank (Mantel-Cox) test. **B)** Tumours from B16F10-OVA tumour-bearing mice were analysed at 7 and 14 days post-treatment. Tumour-infiltrating OT-Ι T cells were quantified by flow cytometry. Each dot represents one mouse; data were pooled from two independent experiments. Cell counts were log10-transformed to achieve normality (Shapiro–Wilk test). Statistical significance was determined using an unpaired Welch’s t-test on log-transformed data. **C)** Schematic for in vivo experiment (top). E0771-hHer2 tumour growth represented as mean tumour size (middle) of n = 4 (non-treated), n = 6 (A485 pre-treated, CAR T cells)), and n = 6 (control CAR T cells). Data represented as mean ± SEM, P value was calculated using a mixed-effects model including time, treatment group (column), and their interaction (time × column). **D)** Schematic for in vivo experiment (top). OVCAR3-LeY+ tumour growth represented as mean tumour size (middle) of n = 4 (non-treated), n = 6 (A485 pre-treated, CAR T cells)), and n = 6 (control CAR T cells). Data represented as mean ± SEM, P value was calculated using a mixed-effects model including time, treatment group (column), and their interaction (time × column). **E)** Summary schematic indicating that CBP and p300 acetylate asymmetric target loci, leading to the paralogs regulating distinct transcriptional programs. CBP targeting leads to an enrichment of a stemness phenotype and adoptive transfer of CBP perturbed T cells enhances anti-tumour immunity.

The mechanistic basis for CBP/p300 asymmetry lies in the uneven distribution of paralog dependency across the genome. CBP-dependent regions are enriched at promoters associated with metabolic and effector programs, whereas p300-dependent regions are enriched at enhancers linked to memory and progenitor states. Upon CBP loss, effector loci lose acetylation without compensation, while p300 maintains acetylation at memory-associated loci, accompanied by selective accumulation of H3K4me1. Stem-like programs therefore emerge not because they are directly induced by CBP inhibition or loss, but because the chromatin states underlying effector identity are more sensitive to CBP-mediated acetyltransferase disruption than those maintaining memory-associated programs. More broadly, this raises the possibility that effector T cell differentiation presents a catalytically fragile chromatin state, whereas progenitor and memory associated states are epigenetically maintained. Asymmetry may emerge from the differential dependency on acetyltransferase activity at sites where chromatin states need to be maintained, versus those at which an active landscape needs to be established de novo, such as is the case at effector genes. The basis for this asymmetry remains incompletely understood, but may reflect differences in chromatin occupancy, transcription factor recruitment, catalytic activity, or enhancer architecture between CBP and p300 (*37–39*).

These findings also have implications for adoptive T cell therapy. During CAR T cell manufacturing, the T cell differentiation state must be balanced against the need for robust ex vivo expansion (*40, 41*). Transient CBP perturbation preserved T cell expansion while enriching less differentiated and functionally durable T cell states across murine and human adoptive therapy models. The enrichment of stem-like programs following CBP perturbation also raises the possibility that this approach could enhance responses to immune checkpoint blockade (*42, 43*).

Collectively, our study identifies CBP and p300 paralog asymmetry as a mechanism regulating T cell differentiation and demonstrates that transient pharmacological perturbation of CBP-dependent chromatin programs can durably enhance anti-tumour immunity. More broadly, these findings suggest that selective exploitation of paralog asymmetry may provide a generalizable strategy to reprogram cellular identity while preserving core cellular function.

## MATERIALS AND METHODS

### Ethical approval statement

This research and all study protocols have been approved and comply with the Peter MacCallum Animal Experimental Ethics Committee and/or the WEHI Animal Ethics Committee ethical regulations regarding the use of animals. Studies using human peripheral blood mononuclear cells (PBMCs) from healthy donors was approved by the Peter MacCallum Cancer Centre Human Research Ethics committee. Informed consent was obtained from the Australian Red Cross.

### Animal models

NOD scid gamma mouse (NSG), C57BL/6 human-Her2 (hHer2) transgenic mice and C57BL/6 OT-I CD45.1 transgenic mice were bred in the animal facility at the Peter MacCallum Cancer Centre (Melbourne, Victoria, Australia). C57BL/6 wildtype mice were purchased from the Walter and Eliza Hall Institute (WEHI, Parkville, Victoria, Australia). All experiments in the Peter MacCallum Cancer centre used mice from the age of 6 to 20 weeks which were housed in PC2 specific pathogen-free conditions and were approved by the Animal Experimentation Ethics Committee #E610 & #E627 Johnstone, #E671 Darcy and #E696 Neeson. CBP-FKBP and P300-FKBP were bred and housed at WEHI. Breeding and experimental procedures were approved by the local Animal Ethics Committee (AEC 2023.010, 2023.023 and 2026.005).

### Mouse generation

CBP-FKBP and P300-FKBP mice were both generated on a C57BL/6 background by the Melbourne Advanced Gene Editing Centre (MAGEC) laboratory (WEHI). To generate each strain, 20 ng/µL of Cas9 mRNA, 5ng/µL of the respective HDR template vector and 10 ng/µL of the respective sgRNA (CBP: TTGTAGCATTATGAGAGCAT or P300: AGAGACACCTTGTAGTATTT), were injected into the pronucleus of fertilized one-cell stage embryos generated from wildtype C57BL/6J breeders. 24h later, two-cell stage embryos were transferred into the uteri of pseudo-pregnant female mice. PCR validated F0 mice were backcrossed. F1 heterozygote mice were validated by conventional and long-range PCR to ensure the targeting vector had been integrated in the correct orientation and genomic location. Heterozygote mice were subsequently bred to generate homozygous CBP-FKBP and P300-FKBP mice, respectively.

### Cell lines and culture

Primary Mouse and Human CD8+ T cells were isolated and cultured in RPMI medium 10% FBS 100U/mL Penicillin 100 µM/mL Streptomycin, 2mM Glutamax, 0.1mM non-essential amino acids, 110µM β-mercaptoethanol and 1 mM Sodium Pyruvate at 37°C, 5% CO2.

### Isolation and culture of Mouse CD8^+^ T cells

Naïve CD8+ T cells were isolated from murine spleens using the EasySep™ Mouse Naïve CD8+ T Cell Isolation Kit (StemCell #19858). Naïve CD8+ T cells were resuspended in T cell media containing 600unit/ml of r-IL2 and distributed in 6 or 24 well plates (1.2*10^5^ cells per 3ml, per well) pre-treated with CD3 (5ug/ml) and CD28 (1ug/ml) per well. OT-I T cells were obtained by isolating splenocytes from C57BL/6 OT-I CD45.1 mice. Splenocytes were cultured in T cell media containing 600 unit/ml of r-IL2 and 10nM of SIINFEKLOVA_257-264_ peptide for 5 days prior to experiments.

### Isolation and culture of Human CD8^+^ T cells

Fresh whole blood samples were collected and mixed 50:50 with PBS. 15 ml of Ficoll is added slowly to create a gradient then centrifuged. PBMC interface was collected into a new tube and treated with ACK lysis buffer. Cells were then washed and counted and stored in -80°C. PBMCs were activated in bulk resuspending 50*10^6^ into 50ml of T cell media containing 100 unit/ml of r-IL2 and CD3 (30 ng/mL) or Naïve CD8+ T cells were isolated with the EasySep™ Human Naïve CD8+ T Cell Isolation Kit II (StemCell #17968). Isolated naïve CD8+ T cells were resuspended in T cell media containing 100 unit/ml of r-IL2 and activated with Dynabeads™ Human T-Activator CD3/CD28 for T Cell Expansion and Activation (Gibco #11161D) according to instructions.

### Flow cytometry

Cells for staining were collected in a 96 well plate in FACS buffer (2% FCS in PBS) and stained with the relevant antibodies for 30 minutes on ice, followed by two washes with FACS buffer. For intracellular stains, cells were resuspended in 200ul of Fixation Buffer (Biolegend # 420801) for 20 minutes on ice followed by a spin. Cells were washed in 1x Intracellular Staining Permeabilization Wash Buffer (Biolegend #421002) thrice, before staining with relevant antibodies diluted in a 1X permeabilization wash buffer. Cells were washed in the permeabilization wash buffer twice. Where included, prior to analysis Precision Count Beads™ (Biolegend #424902) were directly added to the sample. Cells were analysed on a Fortessa™-X20, FACSymphony™ A3/A5, FACSCanto II (BD Biosciences) or Novocyte (Agilent). Flow cytometry data was analysed using FlowJo software (Tree Star Incorporated, Ashland, OR, USA).

### CRISPR/Cas9 Gene Editing in Naïve CD8+ T cells

Naïve primary murine or human CD8+ T cells were isolated. P3 electroporation reaction buffer was prepared freshly by combining 3.6µl of Supplement 1 to 16.4µl of P3 Primary Cell Solution (Lonza 4D Nucleofector kit #V4XP-3024). The sgRNA/Cas9 ribonuclearprotein (RNP) complex was formed by combining 1ul1 µL of Cas9 (10 mg/ml in 50% glycerol) (#1081059) with 1 µl of sgRNA topped up with sterile PBS to 5 µl. This was incubated for 10 minutes at room temperature to form the RNP complex. Cells were then spun down and resuspended in µ20ul of the P3 reaction buffer per reaction and combined with the RNP. The reaction was then transferred into the wells of the nucleofection strip and bubbles were removed. The nucleofector strip was placed into the Lonza nucleofector and the Pulse DN100 for Mouse T cell, unstimulated pre-configured program was selected. For human naïve T cells the E0-115 program was selected. After electroporation, 125 µl of pre-warmed T cell media was added to the wells and the strip was incubated for 15 minutes at 37°C. Cells were then plated and activated. FACS was performed to determine their phenotypes and lysates were taken for KO validation. sgRNA sequences used were as follows for mouse: Rosa26: 5’-GAAGATGGGCGGGAGTCTTC-3’, Ep300: 5’-CCTGACCCGTCTATGATCCG-3’, Crebbp: 5’-AGCTCTGAAAGATCGCCGCA-3’, Stat1: 5’-GGTCGCAAACGAGACATCAT-3’, Stat3: 5’-TTGGTGTTTCATAATCTCTT-3’. sgRNA sequences for human: AAVS1: 5’-GGGGCCACTAGGGACAGGAT-3’, EP300: 5’-GGTACGACTAGGTACAGGCG-3’, CREBBP: 5’-CCGCAAATGACTGGTCACGC-3’

### CTV labelling

Isolated CD8+ T cells were washed once with PBS/0.1%BSA and resuspended at 2×10^7^ cells/ml. A 5 mM stock of CTV was diluted 1/10 with PBS/0.1%BSA, 10 ul of diluted stock was added per ml of cells for a final concentration of 5 uM. Cells were immediately mixed and incubated at 37°C for 10 min. CTV labelling was stopped by the addition of 5 volumes of ice cold RPMI/5% FCS. 0.2uM Propidium iodide (PI) (Merck/Sigma Aldrich) was added to cell cultures before harvest to identify dead cells by exclusion. To determine the absolute number of live cells per culture, 1×10^4^ CaliBRITE beads (BD Biosciences) were added directly to cell cultures before harvesting for flow cytometry. Total cell number and mean division number were calculated from CTV profiles and bead counts as previously described (44).

### ProteinSimple capillary-based immunoassays

Cells were harvested and lysed in NP40 buffer (150mM NaCl, 0.1% Triton, 50mM Tris-HCL) or 2x Laemmli buffer (0.125M Tris-HCl pH 6.8, 4% SDS, 20% Glycerol) and boiled for 5 or 10 minutes at 95°C. Capillary-based immunoassays were performed following the manufacturer’s protocol using the 66 – 440 kDa Separation Module (Biotechne #SM-FL002 or #SM-W008) and the Anti-Rabbit Detection Module (Biotechne #DM-001). Loading controls were detected using the RePlex^TM^ module (Biotechne #RP-001). Samples were run on the ProteinSimple Jess instrument.

### Immunoblotting

Cells were lysed in 2x Laemmli buffer (0.125M Tris-HCl pH 6.8, 4% SDS, 20% Glycerol) supplemented with cOmplete, EDTA-free Protease Inhibitor Cocktail, (Roche 11873580001) and boiled for 10 minutes at 98°C. Samples were quantified using the Qubit Protein BR assay (Invitrogen) following the manufacturer’s instructions and normalised. Beta-mercaptoethanol (final concentration 5%) and bromophenol blue were added to each sample prior to boiling for 10 minutes at 98°C. Samples were loaded onto a Mini-PROTEAN^®^ TGX™ Precast Protein Gel (Bio-Rad #4561046) and ran in Tris/Glycine/SDS buffer (Bio-Rad #1610772). The Trans-Blot Turbo Transfer system (Bio-Rad) was then used. Membranes were blocked in LI-COR Intercept (TBS) Blocking buffer before incubation with appropriate primary antibody overnight at 4 degrees. Membranes were probed with the relevant secondary antibodies and imaged on an Odyssey CLx or M instrument (LI-COR).

### Murine CAR T production

GP-E86 cells engineered to express retroviral vectors comprising the anti-Her2 CAR. Splenocytes from wildtype C57BL/6 mice were activated in T cell media containing CD3 (5 μg/ml), CD28 (5 μg/ml), IL-2 (100U/ml) and IL-7 (200pg/ml) at 5*10^6^ cells per ml. 24h later, cells were layered onto a ficoll gradient and centrifuged to isolate T cells. The T cell interface is collected into a new tube. Retroviral supernatant from the GP-E86 cells was added to 6 well plates pre-treated with retronectin (40 μg/4ml per well). The viral supernatant was centrifuged onto the retronectin for 30 minutes 1200xg. T cells were resuspended in viral supernatant containing IL-2 (100 U/ml) and IL-7 (200pg/ml), added to the plates at 7-10*10^6^ cells in 5 ml per well and spun down for 90 minutes at 1200xg. This step was repeated the next day. Transduced CAR T cells were then washed, and cultured in fresh T cell media containing cytokines and A485 (0.5μM) for 5 days, then used on day 7 post activation.

### Human CAR T production

PG13 cells were engineered to express a second-generation scFv–anti-Lewis-Y CAR (CD28 and CD3 as well as a truncated human CD34. Human PBMCs were activated in bulk. 48h post-activation retroviral supernatant from the PG13 cells was added to 6 well plates pre-treated with retronectin (40 μg/4ml per well). The viral supernatant was centrifuged onto the retronectin for 30 minutes 1200xg. T cells were resuspended in viral supernatant containing IL-2 (100U/ml), and added to the plates at 7-10*10^6^ cells in 5 mL per well and spun down for 90 minutes at 1200xg. This step was repeated the next day. Transduced CAR T cells were used on day 7 post activation, with 5 days of A485 (0.5μM) treatment post transduction as described above.

### In vivo persistence assays

Spleens were collected from OT-I CD45.1 cg/cg or cg/wt mice, isolated and activated either under untreated or A485 (0.5 μM) conditions. T cells were cultured *ex vivo* for 5 days then washed and mixed at a 1:1 ratio and analysed on FACSymphony™ A5 for their phenotype before being injected intravenously into C57BL/6 mice (5*10^6^ cells/200ul per mice). Retro-orbital bloods were obtained every 7 days from the injected mice, processed and analysed on the FACSymphony™ A5.

### Listeria-ova infection

Spleens were collected from OT-I CD45.1 cg/cg mice, isolated and activated either under untreated or A485 (0.5 μM) conditions. T cells were cultured *ex vivo* for 5 days then washed and analysed on FACSymphony™ A5 for their phenotype before being injected intravenously into C57BL/6 mice (5*10^6^ cells/200ul per mice). Retro-orbital bloods were obtained every 7 days from the injected mice, processed and analysed on the FACSymphony™ A5. After 28 days spleens were harvested and analysed on the FACSymphony™ A5. An equal amount (5*10^4^ cells) of CD45.1 T cells (as % of live splenocytes) was injected intravenously into C57BL/6 mice. These mice were then injected with Listeria-Ova (2.5*10^4^ c.f.u./mouse) through retro-orbital iv. Blood was collected 5 days post Listeria and on day 7 spleens, lymph nodes and bloods were harvested, processed and analysed on the FACSymphony™ A5.

### B16-F10 ova

B16-F10 ova cells were injected subcutaneously into the flank of C57BL/6 mice (2*10^5^ cells/200ul). T cells from OT-I CD45.1 cg/cg mice were isolated and activated either under untreated or A485 (0.5 μM) conditions and cultured *ex vivo* for 5 days then washed and analysed on FACSymphony™ A5 for their phenotype. T cells were then injected intravenously into C57BL/6 mice (5*10^6^ cells/200ul per mice) on day 10 and 13 post tumour inoculation. Tumour growth was monitored every 2-3 days by measuring width and length. Mice were sacrificed when the tumour area reached ≥100 mm^2^ or if there were apparent signs of disease.

### In vivo E0771-Her2

E0771-Her2 cells were injected under anaesthesia in the mammary fat pad of female C57BL/6 hHer2 transgenic mice (2*10^5^/100 μl). 7 days post tumour injection the mice received 4-Gy total body irradiation. Mice then received 1*10^7^ anti Her2 CAR T cells on days 7 and 8 after tumour injection. Every day for 4 days the mice received IL-2 injections intraperitoneally (50.000 units/ml). Tumour growth was monitored every 2-3 days by measuring width and length. Mice were sacrificed when the tumour area reached ≥100 mm^2^ or if there were apparent signs of disease.

### In vivo OVCAR3-LeY

OVCAR3-LeY+ cells were injected subcutaneously into the flank of NSG mice (5*10^5^/200 μl). Once the tumour reached a size around 20 mm^2^ the mice received 0.5-Gy total body irradiation. Mice then received 1*10^7^ anti LeY CAR T cells on day 7 and 8 after tumour injection. Every day for 4 days the mice received IL-2 injections intraperitoneally (50.000U). Tumour growth was monitored every 2-3 days by measuring width and length. Mice were sacrificed when the tumour area reached ≥100 mm^2^ or if there were apparent signs of disease.

### Analysis of immune subsets in tumour, spleen, LNs and blood

100 µL of blood was collected retro-orbitally in 15ul of EDTA (10mM) and transferred into 1000ul of sodium citrate and 1000ul of T cell media. With a glass pipette, 1 mL of lymphocyte separation media (MP biochemicals #50494) was added and slowly released to create a gradient followed by a spin (930xg, 20 minutes, acceleration 6, deceleration 2). The white blood cell interface is collected into a new tube followed by a spin (1430xg, 5 minutes). Cell pellet was resuspended in 200 µL of FACS buffer and stained with the appropriate antibodies. Spleen and lymph nodes were harvested and stored in a 6 well plate filled with ice-cold PBS. Organs were dissociated into a single-cell suspension through a 70 µM cell strainer. A fraction of the cells was then collected in FACS buffer and stained with the appropriate antibodies.

### MACseq

Naïve CD8+ T cells were isolated and seeded into an pre-coated CD3 (5ug/ml) and CD28 (1ug/ml) per well 96 well plate at 2500 cells per well. CD8+ T cells were cultured with various epigenetic targeting compounds at 1 µM final concentration. At 96h the plate designated for FACS analysis was used to establish differentiation status and cell number. 2500 cells were harvested from the plates designated for RNA harvest and washed with ice-cold PBS, cell pellets were frozen at -80°C. Once thawed 15ul of lysis buffer was added to the cell pellet and incubated for 15 minutes at room temperature at 900rpm. 1µl of 10 nM barcoded-MACseq primers was combined with 12.5 µL of the lysate and 7.5µl reverse transcriptase mix and incubated for 2h at 42°C. All wells with barcoded cDNA were then combined into one tube. cDNA concentration and clean-up was then performed using the DNA Clean & ConcentratorTM-100 (Zymo Research #D4030) and RNAClean XP (Beckman Coulter #A66514) and eluted in 22 µl of nuclease free water. cDNA was amplified using KAPA HiFi HotStart ReadyMix (Roche # KK2602) and the quality was assessed on the D5000 Screentape (TapeStation, Agilent). Libraries were prepared for tagmentation using TDE1 enzyme and TD buffer (Illumina) and KAPA HiFi HotStart ReadyMix and custom primers (MACseq P5 PCR and MACseq Indexing Mix) for amplification. Final libraries were purified using DNA AMPure XP beads (Beckman Coulter #A63880) and assessed on the DNA1000 tape. Libraries were sequenced on the Illumina NextSeq500 using the custom sequencing primers and High Output Kit v2.5 75 Cycles (Illumina) with paired-end configuration.

### 3’RNA Quant-seq

For 48h post-activation and treatment analysis, WT C57BL/6, CBP-FKBP and P300-FKBP CD8+ T cells were activated and treated with DMSO, dTAGv1 (500nM) and/or A485 (1µM). For CBP-FKBP timecourse, CBP-FKBP CD8+ T cells were activated and treated with DMSO or dTAGv1 (500nM). For PROTAC experiment, WT C57BL/6 CD8+ T cells were activated and treated with DMSO, CBP PROTAC (100nM) or A485 (500nM). RNA was extracted using RNeasy kit (QIAGEN) following the manufacturer’s protocol. For 48h and PROTAC analyses, libraries were generated with the QuantSeq 3’ mRNA-Seq V2 Library Prep Kit FWD with UDI (Lexogen) following the manufacturer’s instructions. For the CBP-FKBP timecourse, libraries were generated using the QuantSeq 3’ mRNA-Seq Library Prep Kit FWD for Illumina (Lexogen 015) in accordance with the manufacturer’s instructions. Library DNA size distribution was ascertained using a TapeStation (Agilent) and D1000 reagents (Agilent) following the manufacturer’s protocol. Libraries were sequenced on an Ιllumina NextSeq2000 instrument. For A485 treatment (0.5µM) analysis, T cells were collected at specified timepoints in Trizol (Thermo Fisher Scientific, cat. #15596026). RNA was isolated using the Direct-zol RNA Microprep kit (Zymo Research cat. #R2062) according to the manufacturer’s instructions. Libraries were prepared from 100ng of total RNA using the QuantSeq 3’ mRNA-Seq Library Prep Kit (Lexogen) and sequenced in a NextSeq500 sequencer (SE75bp) (Illumina).

### ChIP-seq

For A485 treatment (0.5µM) analysis, 20.000 T cells were collected at specified timepoints and combined with 2000 S2 cells and topped up to 1ml with T cell media. 27µl of 37% formaldehyde was added the sample. Cells were incubated for 10 minutes at room temperature to fix the cells. 115µl of glycine was added and incubated for 5 min at room temperature to stop the fixation reaction. Samples were then sonicated using the S220 Focused-ultrasonicator (Covaris) for 8 minutes. Samples were incubated with an antibody to H3K27Ac (Abcam; cat. #ab4729), and chromatin was isolated with the True Microchip Kit (Diagenode; cat. #C01010130) according to the manufacturer’s instructions. Libraries were prepared using the DNA Library Prep NEB (New England Biolabs) and sequenced in a NextSeq500 sequencer (SE75bp) (Illumina).

### CUT&TAG

CUT&TAG was performed as previously described (Kaya-Okur et al. 2019), with minor modifications. Cells were harvested and resuspended in Wash Buffer (20 mM HEPES pH 7.5; 150 mM NaCl; 0.5 mM Spermidine; 1× cOmplete, EDTA-free Protease Inhibitor Cocktail, (Roche 11873580001)). Concanavalin A coated magnetic beads (Bangs Laboratories # BP531) were prepared by washing and resuspension of beads in Binding Buffer (20mM HEPES pH7.5; 10mM KCl; 1mM CaCl_2_ and 1mM MnCl_2_). Activated beads were added to the cells and incubated at RT for 10 min. The supernatant was removed and bead-bound cells were resuspended in 1mL cold AB buffer (20 mM HEPES pH 7.5; 150 mM NaCl; 0.5 mM Spermidine; 2mM EDTA; 0.05% Digitonin; 0.01% NP-40A; 2% BSA 1× cOmplete, EDTA-free Protease Inhibitor Cocktail, (Roche 11873580001)). Samples were placed on ice for 3 minutes. The supernatant was removed and cells were washed with cold AB buffer. Cells were aliquoted and Ab Buffer containing the desired primary antibody was added to each aliquot prior to overnight incubation at 4 °C. The following day, tubes were placed on a magnet stand and the supernatant was removed. Cells were resuspended in Dig300 buffer (20 mM HEPES pH 7.5; 300 mM NaCl; 0.5 mM Spermidine; 0.02% Digitonin; 0.01% NP-40A; 2% BSA 1× cOmplete, EDTA-free Protease Inhibitor Cocktail, (Roche 11873580001)) and placed on ice for 1 minute, followed by a second wash with Dig300 buffer. Anti-Rabbit nanobody Tn5 (WEHI Protein Production Facility) was prepared in Dig300 buffer and added to each sample prior to incubation at 4 °C for 2-3h with gentle shaking every 30-60 minutes. The supernatant was removed and samples were washed three or four times with Dig300 buffer and with brief incubations on ice between washes. Samples were resuspended in 100µl of Tagmentation buffer (20 mM HEPES pH 7.5; 300 mM NaCl; 0.5 mM Spermidine; 10 mM MgCl_2_, 0.02% Digitonin; 0.01% NP-40A; 1% BSA 1× complete, EDTA-free Protease Inhibitor Cocktail, (Roche 11873580001)) and incubated at 37 °C for 1 h. Following tagmentation, samples were placed on a magnet stand and the supernatant was removed. 50µL of STOP buffer (20mM HEPES pH 7.5; 300mM NaCl; 0.5mM Spermidine; 10mM MgCl_2_; 0.05% Digitonin; 0.01% NP-40A; 0.08% SDS; Thermolabile Proteinase K (NEB #P8111S)) was added to each sample prior to incubation at 37 °C for 1h; and then at 58 °C for 20 minutes. The supernatant was taken, added to 65µL Ampure XP beads (Beckman Coulter) and incubated at RT for 5 minutes. The beads were washed twice with 80% EtOH, airdried for 2 minutes and eluted in nuclease-free water. To index and amplify libraries, eluted samples were mixed with NEBNext HiFi 2x PCR master mix together with a unique combination of i5 and i7 indexing primers. PCR was performed with the following conditions: 72 °C for 5 min; 98 °C for 30 s; N cycles of 98 °C for 10 s and 63 °C for 30 s; final extension at 72 °C for 1 min and hold at 12 °C. 1.3x Ampure XP beads (Beckman Coulter) was added to each sample and incubated at RT for 5 minutes. The beads were washed twice with 80% EtOH, airdried for 2 minutes and eluted in nuclease-free water.

### ATAC-seq

6, 24, 48, and 96h post-activation and post-treatement with either vehicle (DMSO) or 500nM dTAGv1, mouse CD8+ T cells were harvested from 24-well plates and centrifuged at 500g for 5 minutes at 4°C. The supernatant was discarded and cells were resuspended in 1 mL ice-cold PBS and counted. 50,000 cells were aliquoted into fresh 1.5 mL microcentrifuge tubes and centrifuged at 500g for 5 minutes at 4°C. The pellet was resuspended in 50 µL cell lysis buffer [10 mM Tris-HCl pH 7.5, 10 mM NaCl, 3 mM MgCl2, 0.1% NP-40, 0.1% Tween-20, 0.01% Digitonin] and incubated for 3 minutes on ice. 1 mL of wash buffer [10 mM Tris-HCl pH 7.5, 10 mM NaCl, 3 mM MgCl2, 0.1% Tween-20] was added and tubes were inverted three times to mix. Samples were centrifuged at 500g for 10 minutes at 4°C and the supernatant was removed. The nuclei pellet was resuspended in 50 µL transposition mix [1× TD buffer and 1× Tn5 Transposase (Illumina Tagment DNA Enzyme and Buffer Small Kit, cat. no. 20034197), 0.33× DPBS, 0.1% Tween-20, 0.01% Digitonin] and incubated at 37°C for 30 minutes at 1,000 RPM. DNA was purified using a Zymo DNA Concentrator-5 column (Integrated Sciences, cat. no. D4014) and eluted in 15 µL. The optimal number of amplification cycles was determined by qPCR using KAPA Library Quantification Master Mix (Merck, cat. no. KK4621), selecting the cycle number at half-maximum fluorescence minus 2–3 cycles. Libraries were amplified using NEBNext High-Fidelity 2× PCR Master Mix (NEB, cat. no. M0541L) with dual indexing primers, followed by 1.8× SPRI bead purification (SPRIselect, Beckman Coulter, cat. no. B23318) and elution in 23 µL EB buffer. Library size distribution and concentration were assessed using a D5000 ScreenTape assay (Agilent TapeStation). Libraries were quantified within the 100–3,500 bp range and pooled by read depth to a target concentration of ∼5 nM. Sequencing was performed on an Illumina platform with 50 bp paired-end reads, 8 bp dual indexes, and 1% PhiX spike-in, targeting 30–50 million reads per library.

### IP-MS

T cell lysates were generated in triplicate through a multi-lysis fractionation performed similar as previously described (45). Buffers were supplemented with PhosSTOP (Merck) and cOmplete™, EDTA-free Protease Inhibitor Cocktail (Merck) tablets. In brief, cell pellets were resuspended in hypotonic wash buffer (10 mM HEPES pH 7.5, 10 mM potassium chloride, 1.5 mM magnesium chloride (MgCl_2_), and incubated on ice for 35 minutes. Nuclei were pelleted at 1,000g for 15 minutes at 4°C, supernatant discarded, and washed in hypotonic buffer followed by centrifugation at 1000g for 15 minutes at 4°C. Nuclei were resuspended in nucleoplasmic lysis buffer (20 mM HEPES pH 7.9, 1.5 mM MgCl_2_, 150 mM potassium acetate, 10% (v/v) glycerol, 0.05% (v/v) NP-40) and incubated on ice for 20 minutes. Chromatin was pelleted at 20,000g for 20 minutes at 4°C and supernatant was collected as the nuclear fraction and stored on ice. Chromatin was resuspended in chromatin digestion buffer (20 mM HEPES pH 7.9, 1.5 mM MgCl_2_, 10% (v/v) glycerol, 0.05% (v/v) NP-40, 150 mM sodium chloride (NaCl) and benzonase (1:1000 enzyme:buffer)) and incubated on ice for 1h. The low salt fraction was then centrifuged at 20,000g for 20 minutes at 4°C and supernatants were pooled into their respective nuclear fraction. Pellets were resuspended with high salt chromatin digestion buffer (20 mM HEPES pH 7.9, 3 mM ethylenediaminetetraacetic acid (EDTA), 1.5 mM MgCl_2_, 10% (v/v) glycerol, 500 mM NaCl, and 0.1% (v/v) NP-40) and incubated on ice for 20 minutes. Pellets were resuspended in high salt dilution buffer (20 mM HEPES pH 7.9, 3 mM EDTA, 1.5 mM MgCl_2_, 10% (v/v) glycerol, 0.1% (v/v) NP-40) and centrifuged at 20,000g for 20 minutes at 4°C and combined with previous nuclear fractions. Lysates were quantified using a QuBit assay and immunoprecipitations were carried out on ∼700 μg of protein. Two micrograms of either Rabbit IgG (Bethyl Laboratories) or CBP antibody (Cell Signaling Technology #7389) were added to their respective sample and incubated with rotation at 4°C overnight. Protein A/G beads (Pierce) were washed 2X with PBS and resuspended in IP Wash Buffer (150 mM NaCl, 20 mM Tris-HCl pH 7.5, 1.5 mM MgCl_2_, 3 mM EDTA, 10% Glycerol, 0.1% NP-40). Beads were added to samples and incubated at 4°C with rotation for 4.5h. Beads were then washed 5X with IP Wash Buffer and eluted in Elution Buffer (100 mM Tris-HCl pH 7.5, 1% SDS, 0.5 mM EDTA) at 65°C for three minutes. Two more elutions were performed, pooled and snap frozen prior to Filter Assisted Sample Preparation (FASP) cleanup. Protein digestion was carried out using a modified FASP protocol (46). Centrifugation steps were performed at 14,000g for 10–15 min at room temperature using Vivacon 500 filter units with a 30 kDa molecular weight cut-off (Sartorius, VN01H22). Protein elutions were loaded onto FASP columns and were solubilised in 6M Urea and reduced with 10 mM tris(2-carboxyethyl)phosphine (TCEP) for 30 min at RT. Columns were centrifuged and washed with a Urea/Tris buffer (6M Urea, 100 mM Tris-HCl pH 7.6). Proteins were alkylated with 50 mM iodoacetamide (IAA) prepared in Urea/Tris buffer, followed by incubation in the dark for 20 minutes at RT. Columns were washed three times with Urea/Tris buffer and subsequently three times with 50 mM ammonium bicarbonate (AmBic). Flow-through was discarded after each wash. Trypsin digestion was performed by adding 1 µg Trypsin Gold in 50 mM AmBic to each column and incubated overnight at 37°C. Columns were then transferred to fresh collection tubes and centrifuged. An additional 50 µL of 50 mM AmBic was added to recover remaining peptides, followed by a final centrifugation. Peptides were lyophilized to dryness using a CentriVap (Labconco) before being reconstituted in 30 µL of 0.1% Formic Acid (FA)/2% acetonitrile (ACN) prior to mass spectrometry analysis.

### MS analysis and searching

Peptides (3 µl) were separated by reverse-phase chromatography on a C18 fused silica column (inner diameter 75 µm, OD 360 µm × 15 cm length, 1.6 µm C18 beads) packed into an emitter tip (IonOpticks), using a nano-flow HPLC (M-class, Waters). The HPLC was coupled to a timsTOF Pro (Bruker) equipped with a CaptiveSpray source. Peptides were loaded directly onto the column at a constant flow rate of 400 nl/min with buffer A (99.9% Milli-Q water, 0.1% FA) and eluted with a 30-min linear gradient from 2 to 34% buffer B (99.9% ACN, 0.1% FA). The timsTOF Pro was operated in diaPASEF mode using Compass Hystar 5.1. MS settings were as follows: Mass Range 100 to 1700m/z, 1/K0 Start 0.6 V·s/cm2 End 1.6 V·s/cm2, Ramp time 100ms, Lock Duty Cycle to 100%, Capillary Voltage 1400V, Dry Gas 3 l/min, Dry Temp 180°C. The collision energy was ramped linearly as a function of the mobility from 59 eV at 1/K0 = 1.6 V·s/cm2 to 20 eV at 1/K0 = 0.6 V·s/cm2. DIA data were analysed using DIA-NN (Demichev et al., 2022) 1.8.1 in library-free mode. diaPASEF .d files were searched against reviewed sequences from UniProt Mus musculus reference database (2021) with the following settings: trypsin specificity, peptide length of 7-30 residues, cysteine carbidomethylation as a fixed modification, variable modifications set to N-terminal protein acetylation and oxidation of methionine, the maximum number of missed cleavages at 1. All data analysis was performed using Perseus software (version 1.6.2.3) (47) and subsequently visualised in R. Intensities were log2-transformed, missing IgG intensities were imputed using default settings based on a normal distribution, and were filtered such that at least 2 intensities were detected in the CBP IP. A student’s T-test (two-sided) (FDR = 0.05) was performed between IgG and CPB IP conditions.

### MACseq Read alignment and matrix generation

Paired-end Fastqs from the two 96h biological replicates were demultiplexed with bcl2fastq (v2.17.1.14) and quality-assessed with FastQC (v0.11.5). Reads were aligned to mm10 with STARsolo (STAR v2.7.11b) under the CB_UMI_Simple barcode mode (--soloType CB_UMI_Simple --soloBarcodeReadLength 25 --soloCBstart 1 --soloCBlen 10 --soloUMIstart 11 --soloUMIlen 15), with the cell-well barcode whitelist supplied via --soloCBwhitelist. R2 carries the cDNA and R1 carries the cell barcode and UMI, supplied to STAR in that order (--readFilesIn R2.fastq.gz R1.fastq.gz). The STAR index was built from the mm10 reference (https://hgdownload.soe.ucsc.edu/goldenPath/mm10/bigZips/mm10.fa.gz) and the GENCODE M25 annotation (https://ftp.ebi.ac.uk/pub/databases/gencode/Gencode_mouse/release_M25/gencode.vM25.annotation.gtf.gz). Filtered cell-by-gene count matrices for each replicate were carried forward.

### Quality filtering and normalisation

Count matrices for both replicates were imported into Seurat (v4.3.0.1; SeuratObject v4.1.3) and merged into a single object. The merged object was restricted to protein-coding genes annotated in Ensembl (mouse), with mitochondrial (mt-) and ribosomal (Rpl, Rps) genes removed. Counts were log-normalised with NormalizeData, all genes were declared variable features, and the data were scaled with ScaleData. Principal component analysis was performed on the scaled matrix (50 PCs), and UMAP was computed on the variable features.

### Derivation of memory and effector signatures

Memory and effector signature genes were derived empirically from the on-plate FACS-sorted reference populations. Differential expression between SORT_CM and SORT_EM cells was computed with FindMarkers using a negative binomial test (test.use = “negbinom”, min.cells.group = 2) on log-normalised expression. Genes with raw P ≤ 0.05 and positive log2FC were assigned to the memory signature; genes with raw P ≤ 0.05 and negative log2FC were assigned to the effector signature. For per-cell UCell scoring, the top 500 genes per direction (ranked by absolute log2FC) were retained. For linear discriminant analysis, all significant genes in both directions were retained (1,470 genes total).

### UCell scoring and treatment ordering

Sorted reference populations and ambiguous or under-replicated treatments (DMSO, DZNeP, JQ1, YKL-5-124) were removed, and the remaining drug-treated object was re-normalised, re-scaled, and re-embedded as above. Each cell was scored against the memory and effector signatures using UCell v2.4 (AddModuleScore_UCell). Per-cell scores were z-scored across all cells, and a composite Mem - Eff z-score was computed. Treatment-level means of this z-score defined the ordering of compounds along the effector/memory axis (effector-skewing low, memory-skewing high).

### Linear discriminant analysis

Raw counts from the drug-treated object were variance-stabilising-transformed with DESeq2 (vst, blind = TRUE), and plate effects were removed with limma::removeBatchEffect using Plate_ID as the batch variable. The full (uncapped) memory/effector signature gene set was used as features and Treatment as the class label, with the LDA model fit by MASS::lda. The first ten linear discriminants were retained for downstream UMAP embedding (umap::umap). A separate LDA was fit on the top 5,000 most variable VST-transformed genes (rather than the memory/effector signature) to identify the 50 genes with the largest absolute LD1 loadings as the strongest LD1-driver gene set. GO Biological Process enrichment of the top 50 LD1-driver genes was performed with clusterProfiler::enrichGO against the org.Mm.eg.db annotation, using the 5,000 most variable VST-transformed genes (the LDA input) as the background gene universe. Terms passing Benjamini-Hochberg adjusted P < 0.05 and q < 0.1 were considered significant. The top 20 terms by adjusted P-value were visualised.

### Pairwise drug contrasts

Single-cell differential expression for the volcano plots and correlation scatters was computed with FindMarkers using the negative binomial test on the data slot (test.use = “negbinom”, min.cells.group = 2) for four contrasts: A485 vs Untreated, MK2206 vs Untreated, A485 vs MK2206, and Vorinostat vs Untreated. Volcano plots displayed avg_log2FC on the x-axis and -log10(P) on the y-axis. For the pairwise correlation scatters between drug-vs-Untreated log2FC vectors, Pearson R was computed across the merged gene set; genes significant and concordant in both contrasts were highlighted.

### 3’RNA Quant-Seq analysis

Adapter trimming and quality control were performed with Trimmomatic v0.39 (SE -threads 8 -phred33 ILLUMINACLIP:primers_adapters.fa:2:30:10:8:TRUE LEADING:3 TRAILING:3 SLIDINGWINDOW:4:15 MINLEN:36). Trimmed reads were aligned to the mouse reference with STAR v2.7.11b (--alignIntronMax 5000 --clip3pAdapterSeq AAAAA) and assigned to gene exons with featureCounts (Rsubread v2.18.0) using a custom GENCODE-derived annotation that included intronic features (gencode_with_introns.gtf), with GTF.featureType = “exon”, GTF.attrType = “gene_name”, strandSpecific = 1 (forward-stranded, consistent with STAR-flipped Quant-Seq chemistry) and countMultiMappingReads = TRUE.

### Differential expression analysis: 48h isolation experiments

Exonic, polyA-selected read counts for the 48h experiment (WT_DMSO, CBP_DMSO, CBP_dTAG, WT_dTAG, WT_A485; three biological replicates per group) were TMM-normalised with calcNormFactors (edgeR). Lowly-expressed genes were removed using the cpm-based threshold cpm > log2(10/M + 2/L) in at least three samples, with M and L the median and mean library size in millions (. The filtered count matrix was transformed with voomWithQualityWeights (limma) under a no-intercept group-means design and fitted with lmFit. Two pre-defined contrasts were tested: CBP_dTAG-CBP_DMSO and WT_A485-WT_DMSO. Empirical Bayes moderation was applied with eBayes, and per-gene log2FC, t-statistic and Benjamini-Hochberg-adjusted P-values were extracted with topTable. Principal component analysis on the same voom-normalised expression matrix, before and after exclusion of the p300-dTAG samples, was used to confirm the experimental separation that motivated their independent modelling (below). The p300-dTAG repeat experiment (four DMSO and four dTAG replicates, run independently of the CBP/A485 isolation) was processed identically with a stricter low-count filter (≥ 6 samples) and the dTAG-DMSO contrast tested (https://f1000research.com/articles/5-1408).

### Pairwise concordance between contrasts

Per-gene log2FC was compared between the CBP and A485 isolation contrasts, and between the p300 repeat and A485 contrasts, by Pearson correlation across all shared genes and restricted to genes significant in both (adjusted P < 0.05).

### Set overlap and CBP-dTAGv1/A485-specific gene sets

Upregulated and downregulated gene sets per contrast (adjusted P < 0.05) were intersected as Euler diagrams using a custom ggforce::geom_ellipse wrapper around eulerr::euler. Genes consistently regulated in CBP-dTAG and A485 but not in p300-dTAG (“CBP/A485-specific” sets) were extracted separately for the UP and DOWN directions. Per-gene voom-normalised log2-CPM was averaged across replicates for each of CBP_DMSO, CBP_dTAG, WT_DMSO and WT_A485, row-z-scored, clipped to ±2 and visualised as a heatmap. Rows were ordered by the CBP_dTAG-CBP_DMSO z-score difference.

### Gene set enrichment analysis

Gene set enrichment analysis was performed using fgsea in R against CD8+ T cell state signatures curated from four sources: Im et al. 2016 (GSE84105; naive, CXCR5+, Tim3+), Milner et al. 2020 (GSE157072; naive, TCM, TEM, conventional TEM, ttem, MP, TE), Beltra et al. 2020 (GSE149876; TexProg1, TexProg2, TexInt, TexTerm), and selected MSigDB C7 collections (GSE9650 series; human gene symbols mapped to mouse orthologues via msigdbr). **GSE84105**(42): Raw microarray expression data were downloaded from GEO using the GEOquery package. Data were log2-transformed after confirming non-log scale by quantile inspection. Probes were mapped to gene symbols using the GPL1261 platform annotation, and duplicate genes were resolved by retaining the probe with the highest mean expression. A linear model was fitted using limma, with one-vs-rest contrasts defined for each population (weight = 1/*n* - 1; where *n* is the total number of groups; 1/2 per comparison group).

#### GSE157072(48)

Processed TPM count data were downloaded from GEO supplementary files. Data were log2(TPM + 1) transformed and filtered to retain genes with mean expression > 1 in at least one population. A linear model was fitted using limma with one-vs-rest contrasts (weight = 1/6 per comparison group).

#### GSE149876(49)

Pre-normalised count data were loaded directly from the GEO supplementary file. A linear model was fitted using limma with one-vs-rest contrasts (weight = 1/3 per comparison group). For all sets, differentially expressed genes were identified using empirical Bayes moderation, and the top 500 upregulated genes (adj.P.Val < 0.05, logFC > 0) per contrast were retained as signatures. Genes were ranked using per-gene t-statistics computed across replicates of the relevant treatment (CBP-dTAG, A485, P300-dTAG) and matched DMSO controls. To ensure a common gene universe across the three comparisons, ranking was restricted to genes detected in both the CBP/A485 and P300 voom-normalised expression matrices. fgsea was run with 10,000 permutations, minSize = 10, maxSize = 500, P-values were Benjamini-Hochberg-adjusted within each comparison. Signatures were classified as **antagonistic** when CBP-dTAGv1 and A485 shared NES sign opposite to P300-dTAGv1 (|NES P300| > 0.5), and as **shared** when all three conditions were concordant for NES sign with at least one |NES| > 1.0. Results were displayed as dot plots with NES on a divergent colour scale, point size proportional to -log10(adjusted P), and asterisks indicating significance (*padj < 0.05, **padj < 0.01, ***padj < 0.001); black outlines mark FDR < 0.05.

The same signatures were tested for enrichment across the CBP-dTAGv1 (6, 24, 48, 96h vs matched DMSO) and A485 (2, 8, 24, 32, 96h vs matched untreated) timecourses. For each timepoint, genes were ranked by signed -log10(P-value) (sign(logFC) ×-log10(P.Value)) from the corresponding limma-voom contrast, and fgsea was run with same parameters as described above; P-values were Benjamini-Hochberg-adjusted within each timepoint.

### Signature intersection analysis

To identify genes shared across functionally related state signatures, the Im, Milner and Beltra one-vs-rest signatures were partitioned into two thematic groups (Group 1: Im_Naive ∪ Milner_Naive ∪ Beltra_TexProg1/2 ∪ Milner_TCM ∪ Milner_MP; Group 2: Im_Tim3 ∪ Beltra_TexInt ∪ Beltra_TexTerm ∪ Milner_ttem ∪ Milner_TE) and combinatorial intersection sizes computed with ComplexHeatmap::make_comb_mat. Ιntersections containing ≥ 10 genes were visualised as UpSet plots. Genes from all degree ≥ 2 intersections were further filtered to those significant in the matching direction (adjusted P < 0.05; logFC > 0 for Group 1 and < 0 for Group 2) at 48h or 96h post-CBP-dTAGv1. For these filtered genes, voom-normalised log2-CPM was averaged per group, row-z-scored, and the dTAGv1-DMSO z-score difference plotted as a heatmap with rows split by intersection pattern.

### CBP-dTAGv1 and A485 timecourse differential expression

Counts from the CBP-dTAGv1 timecourse (5 replicates per condition at each of 6, 24, 48 and 96 h, plus a 0 h DMSO reference) were loaded and six outlier libraries removed (replicate 1 of both 24 h conditions, replicates 3 and 4 of both 6 h conditions). Lowly-expressed genes were filtered with cpm > log2(10/M + 2/L) in ≥ 28 samples, TMM-normalised and transformed with voomWithQualityWeights. Per-timepoint dTAGv1 vs matched DMSO contrasts were fitted with lmFit/contrasts.fit and Benjamini-Hochberg-corrected within timepoint. The A485 timecourse (Naive, DMSO and A485 at 2, 8, 24, 32 and 96h) was processed identically with the low-count filter applied across ≥ 14 samples, and A485 vs matched DMSO contrasts tested per timepoint.

### Transcription factor activity inference and state concordance

Pre-computed PageRank scores from the Taiji2 mouse CD8+ T cell atlas were obtained from the Wang lab repository (https://github.com/Wang-lab-UCSD/Taiji2, figures/Fig1). Atlas samples were mapped to ten states (Naive, MP, TE, TCM, TEM, TexProg1, TexProg2, TexProg, TexInt, TexTerm) and PageRank scores averaged across the samples assigned to each state. Tissue-resident memory (RM) states were excluded throughout. Per-state averages were z-scored per TF across states and clipped to ±3 prior to visualisation.

For each timepoint of the CBP-dTAG (6, 24, 48 and 96h) timecourse, atlas TFs differentially expressed at adjusted P < 0.05 in the corresponding limma-voom contrast were selected (direction-agnostic). State concordance was computed as the Spearman correlation between each TF’s log2FC at that timepoint and its state-specific PageRank z-score, run independently per state; P-values were Benjamini-Hochberg-adjusted across states within each timepoint. Positive ρ identifies states whose PageRank activity profile matches the upregulated TF set, and negative ρ identifies states matched by the downregulated set.

For downstream characterisation of concordant TFs at 48 h post-CBP-dTAG, states with adjusted concordance P < 0.05 were retained. For each retained state, the matched-direction subset of significant atlas TFs (upregulated TFs at positive-ρ states; downregulated TFs at negative-p states) was ranked by state-specific PageRank z-score and the top 15 TFs per state were taken forward. Their voom-normalised log2-CPM was averaged per timepoint × condition (0-96h, DMSO and dTAG), z-scored across averaged groups and visualised as a heatmap with rows split by concordant state and ordered within each split by PageRank z-score. The same TFs were highlighted on per-timepoint volcano plots, coloured by their assigned concordant state, to track their kinetics across the CBP-dTAG timecourse.

### CUT&TAG processing and differential peak analysis

Paired-end CUT&TAG reads were aligned to the mm10 mouse reference genome using Bowtie2 (50) in end-to-end mode with the --very-sensitive preset and the parameters --no-mixed --no-discordant --phred33 -I 10 -X 700. This configuration excludes mixed and discordantly aligned read pairs and restricts fragment lengths to 10-700 bp. To enable spike-in normalisation, the same reads were aligned in parallel to the *Escherichia coli (E.coli)* K-12 substr. MG1655 reference genome (GenBank U00096.3) using identical Bowtie2 parameters with the additional flags --no-overlap --no-dovetail (Zheng, Ahmad & Henikoff, 2020; https://yezhengstat.github.io/CUTTag_tutorial/). Spike-in sequencing depth was extracted from the resulting alignments and used to compute per-sample scale factors as described in the differential analysis section.

H3K27ac peaks were called using MACS2 (51) on paired-end alignments (-f BAMPE) against the mm10 genome (-g mm), retaining all duplicates (--keep-dup all) and using default narrow-peak mode. For CBP CUT&TAG samples, each library was paired with a timepoint-matched IgG control and peaks were called with stringent parameters: q < 0.01, minimum peak length 500 bp, and maximum gap 20 bp (--min-length 500 --max-gap 20). For p300 CUT&TAG samples, each library was paired with a condition-matched IgG control (DMSO or dTAG) at the corresponding timepoint, and peaks were called at q < 0.05, minimum peak length 200 bp, and maximum gap 30 bp (--min-length 200 --max-gap 30). A union master peak set was constructed by merging MACS2 narrowPeak calls from all CBP and p300 H3K27ac CUT&TAG libraries (both conditions, all replicates, all timepoints) into a single non-redundant set using GenomicRanges::reduce(). Peaks overlapping the ENCODE mm10 blacklist v2 (52) by ≥1 bp were removed as whole units using subsetByOverlaps(invert = TRUE). The blacklist was retrieved directly from the Boyle Lab GitHub repository (https://github.com/Boyle-Lab/Blacklist).

Paired-end reads from each BAM file were counted over the post-blacklist union peak set using chromVAR::getCounts. Differential analysis was performed in DESeq2 with the design ∼ Replicate + Condition and contrasts comparing dTAG to DMSO at each timepoint (6 h, 24 h, 48 h, 96 h for CBP; 24 h, 48 h for p300). No pre-filtering of low-count peaks was applied; low-count instability was handled internally by adaptive shrinkage (lfcShrink(type = “ashr”)) and Cook’s distance outlier detection. For the p300 analysis, dispersion was estimated with fitType = “local” because the default parametric fit did not adequately capture the mean-dispersion relationship in these data. Peaks were considered significant at adjusted p < 0.05 (Benjamini-Hochberg).

Two normalisation strategies were applied, matched to the data type. CBP libraries were normalised using residual e.coli DNA scale factors, computed per sample as 10,000/spike-in sequencing depth. DESeq2 size factors (median-of-ratios) were divided by the spike-in scale factors before re-estimating dispersions and running the Wald test, since DESeq2 size factors and spike-in scale factors follow opposite conventions and division yields the correct adjustment for chromatin input differences. For p300 libraries, in which no sufficient residual e.coli DNA was detected, TMM scale factors (53) were computed upfront over the union peak set in edgeR (calcNormFactors(method = “TMM”)), with peaks retained for TMM estimation only if CPM > 1 in at least two samples. Effective library sizes were defined as library size × normalisation factor, and per-sample scale factors as the mean effective library size divided by each sample’s effective library size. TMM scale factors were multiplied into the DESeq2 size factors before re-estimating dispersions. Computing TMM factors over the union peak set ensured the composition correction was estimated from the same genomic landscape on which DESeq2 modelled differential signal.

### Genomics feature annotation and kinetics analysis

Union peaks were classified into six groups based on the sign of the DESeq2 ashr-shrunken log2 fold change (dTAG vs DMSO) at 48 h in CBP and p300 datasets, restricted to peaks tested in both (universe = peaks with non-NA padj in both): co-lost (log2FC < 0 in both), CBP lost only, p300 lost only, co-maintained (log2FC > 0 in both), CBP maintained only, and p300 maintained only. No padj filter was applied; group assignment was direction based only. Peak coordinates were matched directly between datasets via the shared union peak set. Each group was annotated with ChIPseeker::annotatePeak against TxDb.Mmusculus.UCSC.mm10.knownGene, with promoters defined as ±2 kb around annotated TSSs and gene symbols retrieved from org.Mm.eg.db. ChIPseeker annotation strings were collapsed into simplified categories (Promoter, 5’ UTR, 3’ UTR, Exon, Intron, Downstream, Distal Intergenic, Other) for visualisation.

To track chromatin and transcriptional responses across the CBP timecourse, the three defined peak groups at 48h were used. For each group, the same union peak coordinates were used to quantify H3K27ac, H2BK20ac, H3K4me1, and S2P RNApol II signal at 6, 24, 48, and 96h after CBP degradation. Reads from sorted CUT&TAG BAMs were counted over peaks using Rsamtools::countBam with paired-end, properly-paired, non-duplicate flags, and counts were spike-in normalised by multiplying each library by its scale factor (10000 / *E. coli* sequencing depth). Per-peak percentage signal change was computed as (mean dTag - mean DMSO) / (mean DMSO + 1) × 100. For each group and timepoint the median across peaks was plotted with the interquartile range as a shaded band.

For the transcriptional response, each peak was assigned to its nearest gene by minimum absolute distance to TSS using the ChIPseeker annotation. Genes assigned to more than one peak group were excluded to enforce mutual exclusivity. Bulk RNA-seq counts for matched timepoints were filtered (≥ 10 CPM in ≥ 28 samples), TMM-normalised, and transformed using voomWithQualityWeights (limma). For each group and timepoint, the per-gene delta log2 CPM (mean dTag - mean DMSO) was computed and summarised as median +/-IQR across the gene set.

### Paired H3K27ac and RNA-seq analysis

To visualise chromatin and transcriptional responses jointly at the gene level, the three chromatin groups were further filtered for visualisation purposes: CBP-maintained enhancers (intronic peaks with log2FC > 0 in CBP at 48 h, no padj filter), CBP-only lost (log2FC < 0 in CBP at 48 h, padj < 0.05; not lost in p300), and Co-lost (log2FC < 0 in both CBP and p300 at 48 h, padj < 0.05). Genes assigned to more than one group were excluded across all groups, and one representative peak per gene was retained based on the largest absolute delta log2(normalised count + 1) at 48 h (mean dTAG minus mean DMSO across replicates). H3K27ac response was computed at 6, 24, 48, and 96 h after CBP degradation and at 48 h after p300 degradation. RNA-seq response was expressed as delta log2 CPM (mean dTAG - mean DMSO) at each CBP timepoint using the voom-normalised matrix described above. Both colour scales were independently clipped at the 5th–95th percentile to limit outlier influence. Within each group, rows were ordered by ward. D2 hierarchical clustering on Euclidean distance over the RNA-seq delta log2 CPM trajectory.

To test whether each chromatin group was enriched for transcriptionally responsive genes at 48h, a directional hypergeometric test was performed on gene sets rebuilt independently of the heatmap. All genomic features were retained, each region was assigned to its nearest gene by minimum absolute distance to TSS, and mutual exclusivity across the three groups was re-enforced. The universe was defined as all genes passing the RNA-seq expression filter. DEGs at CBP 48h were identified by limma contrasts with empirical Bayes moderation (lmFit, contrasts.fit, eBayes) and split into UP (logFC > 0, adj.P.Val < 0.05) and DOWN (logFC < 0, adj.P.Val < 0.05) sets. Six tests were performed (three groups × two directions) using phyper(q - 1, m, n, k, lower.tail = FALSE); with p-values corrected across all six tests by Benjamini-Hochberg.

### Curated signature overrepresentation analysis

To test whether the chromatin/transcription intersection gene sets were enriched for specific CD8^+^ T cell differentiation stats, overrepresentation analysis was performed using enricher() from ClusterProfiler against the same curated signature database used for GSEA(42,48,49) one vs rest signatures in addition to 17 selected MSigDB C7 ImmuneSigDB gene sets from the Goldrath, Kaech and GSE9650 collections. Two gene sets were tested: Class I (genes nearest to CBP-lost only H3K27ac peaks that were significantly downregulated at 48h; adj. P < 0.05, logFC < 0) and Class II (genes nearest to CBP-maintained only peaks that were significantly upregulated at 48h; adj. P < 0.05, logFC > 0). The universe was defined as all genes passing the voom expression filter. For each signature fold enrichment was computed as GeneRatio/BgRatio independently for each gene set. To produce a single directional summary per signature, the log2 ratio of Class II to Class I fold enrichment was computed as log2(FE_ClassII/FE_ClassI) such that positive values indicate enrichment in Class II, negative values indicate enrichment in Class I. P values were Benjamini-Hochberg corrected across all signatures. All signatures with non-zero overlap were shown and BH corrected significance is indicated.

### A485 ChIP-seq analysis

Paired-end reads were aligned to the mm10 reference and a dm6 spike-in reference (ChIP-Rx) with Bowtie 2 v2.5 (--local --sensitive-local --no-mixed --no-discordant --phred33 -I 10 -X 700), and the resulting BAMs sorted and indexed with samtools v1.18. PCR duplicates were marked and removed with Picard MarkDuplicates (REMOVE_DUPLICATES=true ASSUME_SORTED=true VALIDATION_STRINGENCY=SILENT), and post-deduplication alignment QC was summarised with samtools flagstat.

ChIP-Rx normalisation followed (54). For each sample, properly paired non-duplicate reads were counted in the spike-in (dm6) and target (mm10) alignments with samtools view -f 0x2 -F 0x4, and a per-sample scaling factor α was computed as α = 1 / Nd, where Nd is the spike-in read count in millions. Spike-in-normalised coverage tracks were generated from the mm10 deduplicated BAMs with deepTools bamCoverage (--binSize 10 –scaleFactor α --outFileFormat bigwig), yielding reference-normalised RRPM bigwigs.

Directional concordance between CBP-dTAGv1 and A485 H3K27ac changes was assessed at the region level by constructing a contingency table of lost (log2FC < 0) and gained (log2FC > 0) regions at 96h, restricted to the shared union peak set. Only regions with |log2FC| > 0.5 in at least one perturbation were included. Enrichment of concordantly changed regions was tested with Fisher’s exact test; the odds ration quantifies fold enrichment over chance.

### Motif analysis

A T cell-specific transcription factor motif database was assembled by intersecting the 583 T cell regulators curated by the Immunological Genome Project (ImmGen) with the HOMER vertebrate motif database (v4.11), retaining only motifs with vertebrate-derived position weight matrices (tcell_all.motifs).

Two query region sets were defined from the 48 h H3K27ac CUT&TAG differential acetylation analysis: Q1 (CBP-lost); the most-negative quintile of CBP-dTAG log2FC at 48 h (top 20% lost) and Q5 (CBP-gained); the most-positive quintile (top 20% gained). To restrict the analysis to TF-bound, accessible chromatin, each query BED was intersected with the union ATAC-seq summit set using bedtools intersect -u; background BEDs were not ATAC-intersected so that motif enrichment was scored relative to the global H3K27ac landscape. For the Q5 regions, queries were further stratified to enhancer regions only: peaks were annotated with ChIPseeker (annotatePeak, mm10, TSS ± 2 kb), and enhancers were defined as peaks falling in non-promoter peaks. Backgrounds were the matched universe minus the query (master peak set minus Q1 for the unstratified panel, all enhancers minus Q5-enhancer for the stratified panel).

Motif enrichment was performed with findMotifsGenome.pl (HOMER v4.11) against the mm10 reference using -size given -mask -mknown tcell_all.motifs -nomotif -p 32, with the matched background passed via -bg. Known motif results were filtered to motifs present in > 10% of target sequences, with foreground-to-background target-occupancy ratio > 1, raw P ≤ 0.01 and FDR ≤ 0.01. Redundant motifs were collapsed by retaining the most significant entry per transcription factor, and the top 25 motifs by HOMER P-value were retained for visualisation. Dot plots were faceted by TF family with TFs ranked within each family by significance.

To identify individual genomic regions with STAT family binding sites, all STAT motifs were extracted from the position weight matrices. Per-region motif instance counts were obtained by annotatePeaks.pl with -m<STAT motifs> -size given -nmotifs on the Q1 CBP and Q1 p300 ATAC-intersected enhancers at 48h. Regions with one or more STAT family motif instances were classified as STAT positive. Overlap between regions was classified by coordinate intersection to determine shared and exclusive regions. Annotated regions were cross referenced with 48h CBP-dTAG and p300-dTAG RNA-seq (padj < 0.05).

## Acknowledgments

The authors wish to dedicate this work to their colleague Johannes Wichmann. We thank the Research Flow Core (RRID:SCR_025550), Genotyping Core (RRID:SCR_025622), Victorian Centre for Functional Genomics (RRID:SCR_025582), Molecular Genomics Core (RRID:SCR_025695), Research Laboratory Support Services (RRID:SCR_025699), Research Animal Core, and Cryopreservation facilities at Peter MacCallum Cancer Centre, and support to them from the Peter MacCallum Cancer Foundation and the Australian Cancer Research Foundation. We thank Vineet Vaibhav, WEHI Proteomics, WEHI Advanced Genomics Facility and WEHI Flow Cytometry for their respective contributions to the study.

## Funding

National Health and Medical Research Council, Ιdeas Grant (J.R.D.).

National Health and Medical Research Council, Ιnvestigator Grant (R.W.J..).

National Health and Medical Research Council, Ιnvestigator grant #2008652 (E.D.H.).

Worldwide Cancer Research (R.W.J. and J.R.D.).

Leukaemia and Lymphoma Society (R.W.J.).

The Kid’s Cancer Project (R.W.J.).

The Barrie Dalgleish Centre for Myeloma and associated Blood Diseases (R.W.J.).

Peter MacCallum Cancer Foundation (R.W.J.).

CSL Centenary Fellowship (S.J.V.).

Snow Medical Fellowship SMRF2021-SF346 (S.J.V.).

National Health and Medical Research Council, Ιdeas Grant (2029625) (C.J.K.).

National Health and Medical Research Council, Ιnvestigator Grant EL2 (2034017) (C.J.K.).

Tour de Cure, Project Grant (C.J.K.).

Phenomics Australia and the Australian Government through the National Collaborative Research Infrastructure Strategy program (H.W.K.)

## Author contributions

Conceptualization: LP, DG, AAH, CJK, SJV, RWJ

Methodology: LP, DG, AAH, IAP, PAB, PKD, PJN, EDH, AJK, HWK, RB, RF, MJH, CJK, SJV, RWJ

Investigation: LP, DG, JW, TMD, CANG, AL, JZ, SN, JDC, Jlai, Jli, GW, DN, PF, MN, MS, AS.

Visualization: LP, DG, AAH

Formal analysis: LP, DG, AAH

Funding acquisition: CJK, SJV, RWJ, H.W.K.

Supervision: CJK, SJV, RWJ

Writing - original draft: LP, DG, AAH, CJK, SJV, RWJ

Writing - review & editing: LP, DG, AAH, CJK, SJV, RWJ

## Competing interests

The Johnstone lab receives research funding from Pfizer, BMS, MycRx, and AstraZeneca. R.W.J. is a co-founder and shareholder of MycRx and receives consultancy payments. R.F. is a scientific lead and co-founder of Ternarx. All other authors declare they have no competing interests.

## Data, code, and materials availability

All reported sequencing data reported in this study are available on the Gene Expression Omnibus, with the following accession numbers: Superseries GSE338724, GSE338161 for CUT&Tag, GSE338242 for ATACseq, GSE338243 for ChIPseq, GSE338644 for RNAseq. The mass spectrometry proteomics data have been deposited to the Proteome Xchange Consortium via PRIDE partner repository with dataset identifier PXD084775. All the other relevant data and materials are available upon request from the corresponding authors.

---

**Fig. S1.**
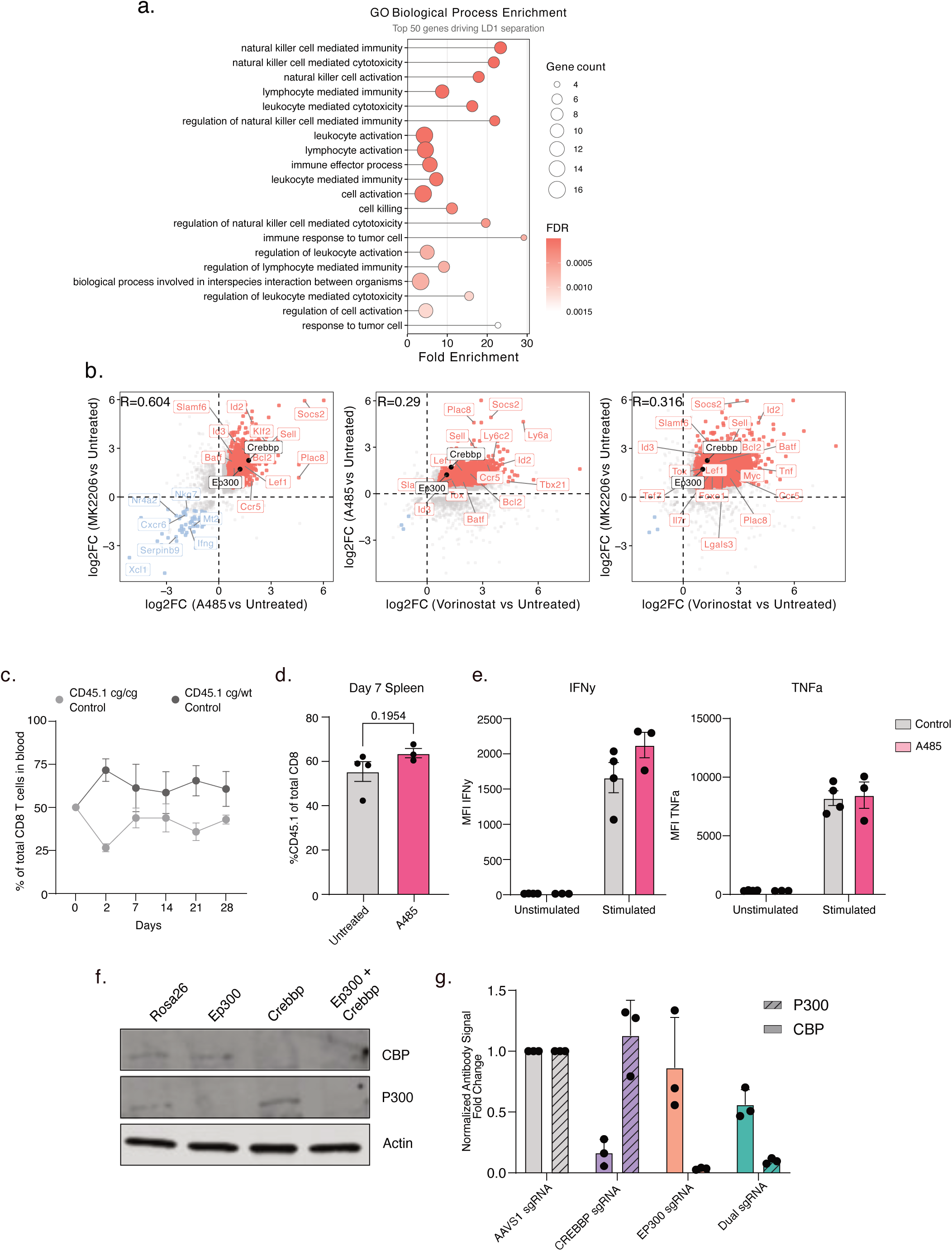
A485 treatment promotes T cell stemness. **A)** GO BP enrichment on top 50 genes by the largest absolute LD1 loading. LDA refitted on the 5,000 most variable genes (VST, batch corrected). **B)** Pairwise log2FC correlation between drugs contrasts. Genes significant (p < 0.05) in both contrasts coloured by direction (coral: up; blue: down). Labels: Selected memory, effector, *Crebbp* and *Ep300* genes labelled. Pearson r indicated. **C)** CD45.1 CD8+ T cell percentage at indicated time points (n *= 6* mice per group). Mean ± SD. **D)** CD45.1 CD8+ control and A485 pre-treated T cells in spleen at day 7 post Listeria-OVA inoculation (*n = 4* control, *n = 3* A485 pre-treated). Mean ± SEM; unpaired two-tailed T test. **E)** OVA peptide stimulated IFNy (left) and TNFa (right) production. Mean ± SEM. **F)** Ιmmunoblot of p300, CBP, and actin protein in murine CD8+ T cells at day 5 post electroporation. **G)** Quantified signal (SimpleWestern^TM^) normalised to Lamin-B1 for P300 and CBP in human CD8+ T cells at day 6 post electroporation.

**Fig. S2.**
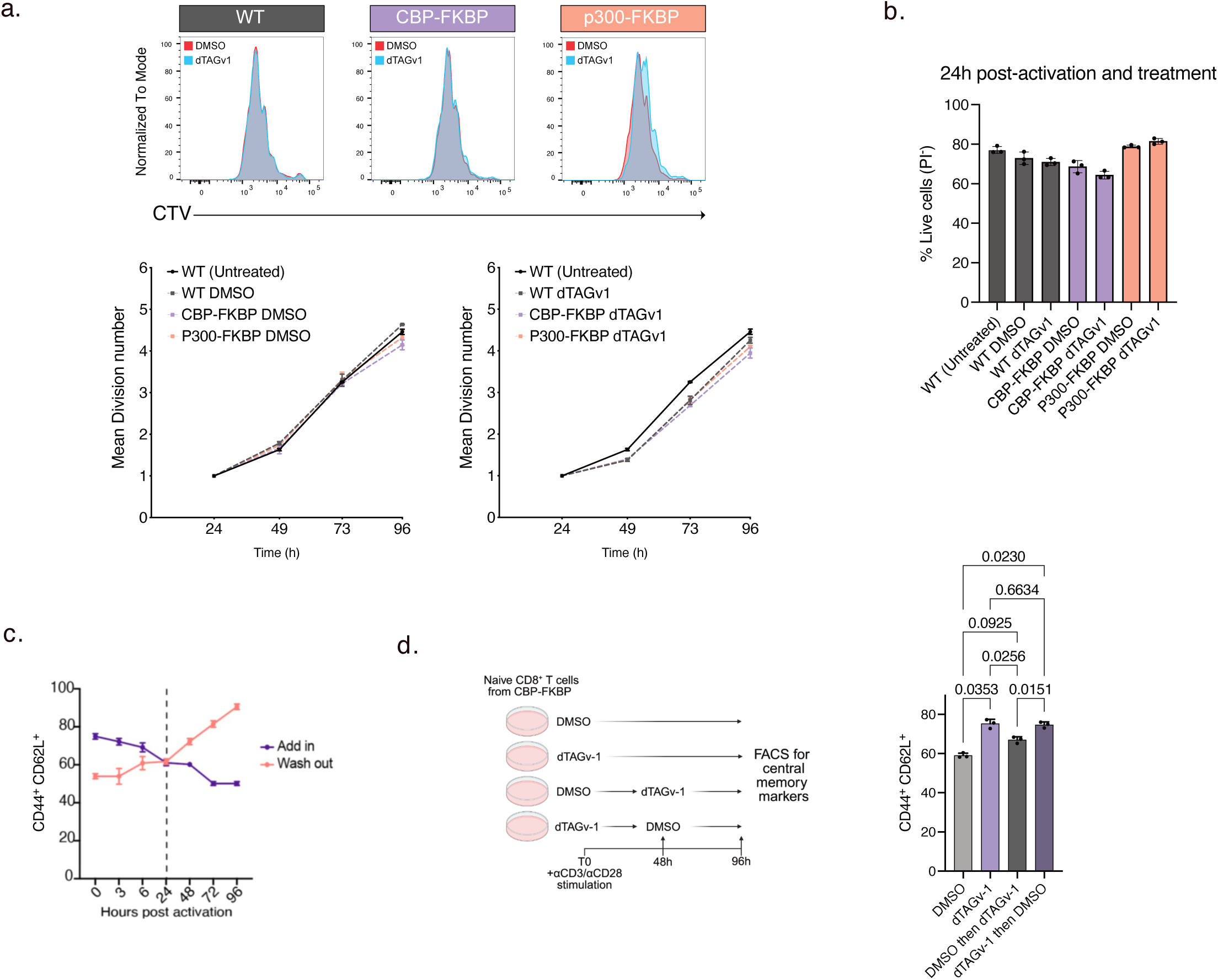
Characterisation of endogenously degron tagged T cells. **A)** Overlaid CellTrace Violet (CTV) representative profiles of CD8+ T cells of the indicated genotype treated with DMSO (red) or dTAGv1 (blue) at day 3 post-activation and treatment (top). Mean division number of DMSO (left) or dTAGv1 (right, 500nM) treated WT (C57BL/6), CBP-FKBP or P300-FKBP CD8+ T cells at the indicated time point (bottom, representative of *n = 3*.) **B)** Percentage live T cells (PI-) 24h post-activation and treatment (n = 3, technical replicates). Mean± SD. **C)** A485 add in/washout at indicated time points. Percentage of CD44+CD62L+ analyzed at day 5(*n = 3*). Mean ± SD. **D)** Schematic of add in/washout workflow (left). Percentage of CD44+CD62L+ CD8+ T cells (right; *n = 3*). Mean ± SD; repeated measures one-way ANOVA Tukey’s test.

**Fig. S3.**
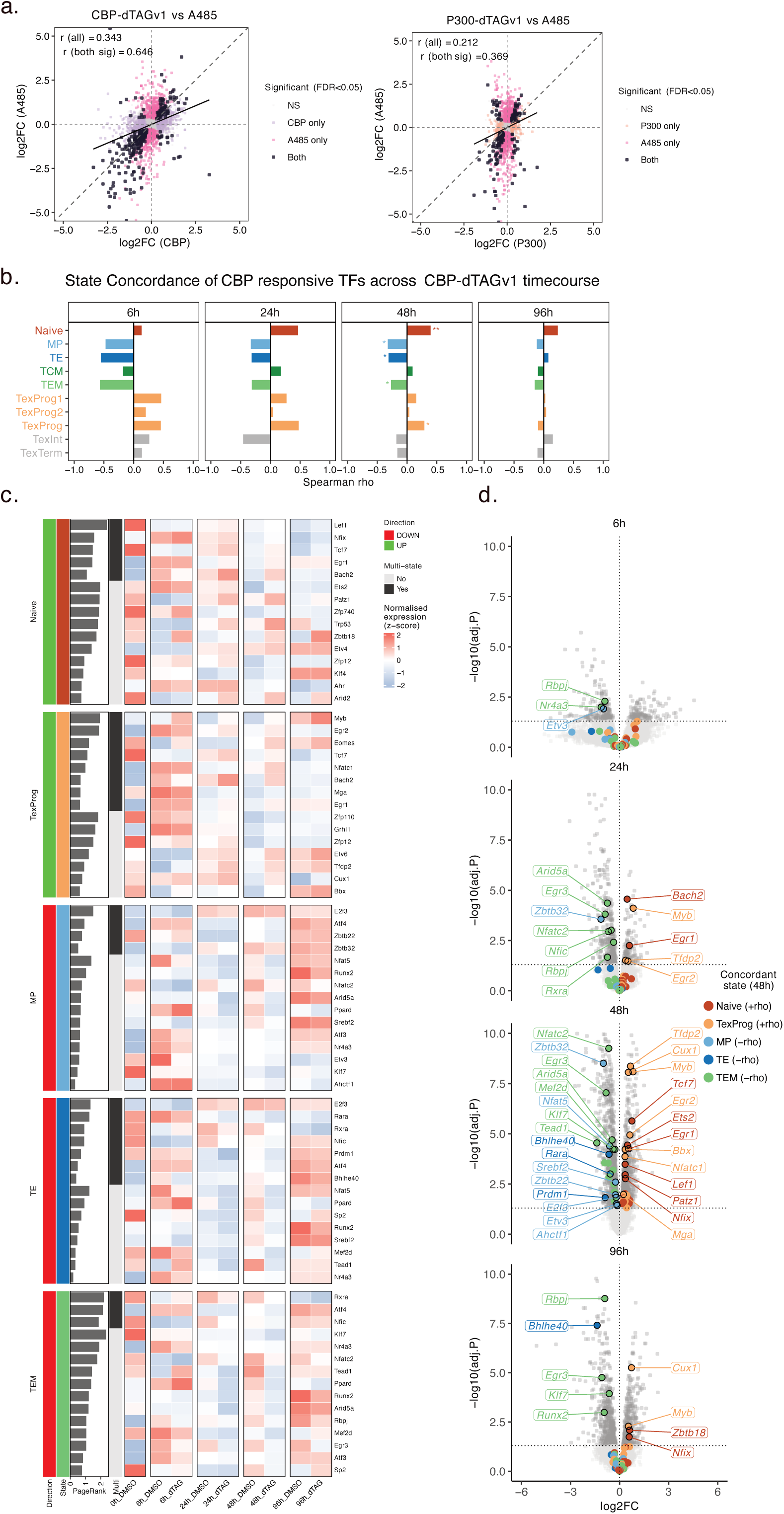
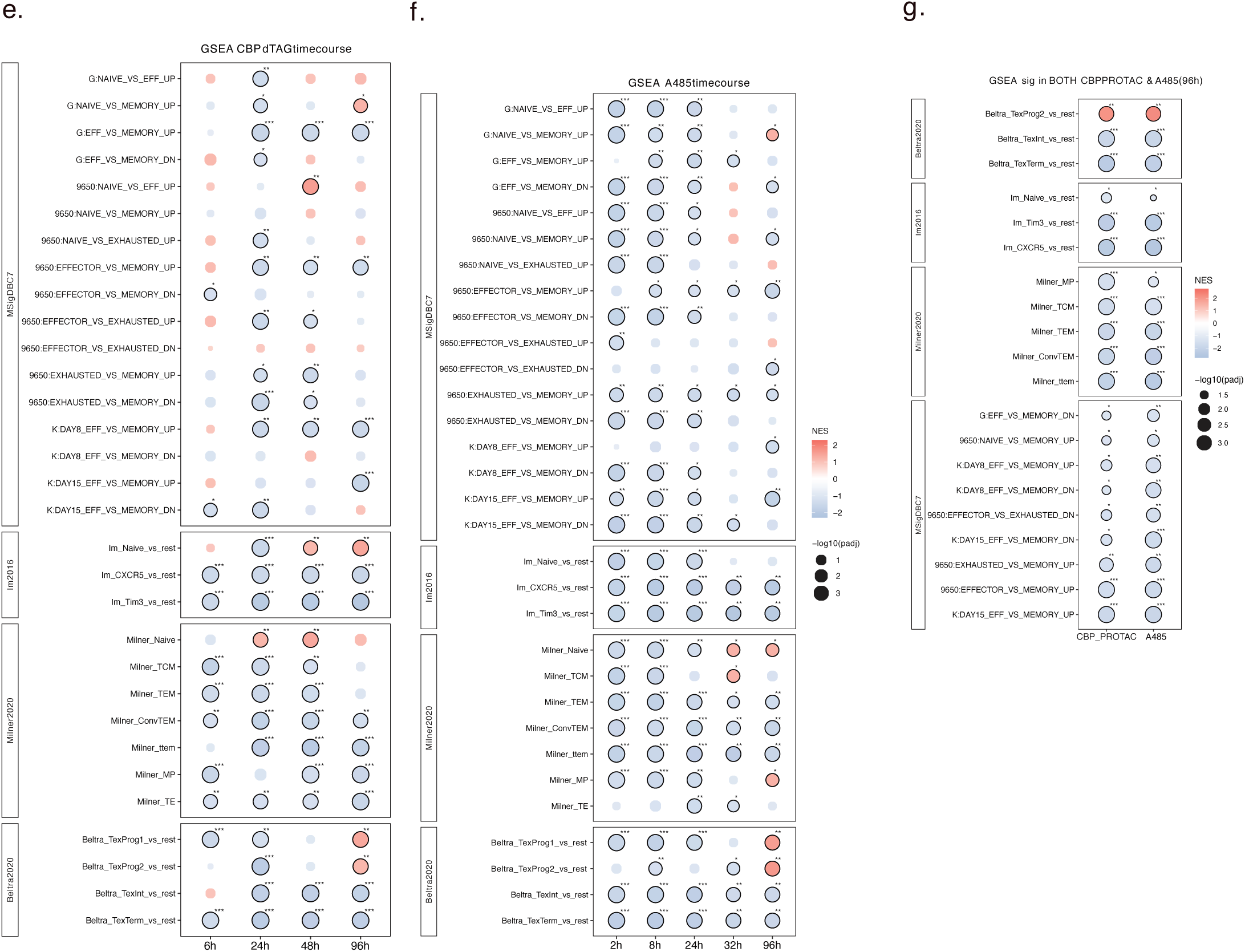
Stem-like T cell states are enriched with CBP degradation. **A)** Per gene RNA-seq log2FC scatter plots comparing CBP-dTAGv1 vs A485 (top, Pearson r = 0.369) and p300 dTAGv1 vs A485 (bottom r= 0.212). Points coloured by significance (Adj.P<0.05). **B)** Spearman concordance between TF expression in CBP-dTAGv1 and CD8+ T cell state activity across the CBP-dTAG time course. At each time point (6, 24, 48, 96 h), DEG TFs (adj. P <0.05) were correlated against their PageRank z-scores in each reference T cell state from a pre-defined CD8+ T cell atlas. Positive Spearman rho, TFs upregulated upon CBP degradation are active in that reference state; negative rho, the opposite. Adj.P * < 0.05, ** < 0.01, *** <0.001 (BH-corrected). **C)** Expression heatmap of state-concordant TFs for each state with significant rho at 48h, top 15 TFs by PageRank z-score are shown. positive-rho states: Up TFs (TF upregulated and ranks highly in the pre-defined reference state); negative-rho states: down TFs. **D)** Significantly differentially expressed TFs associated with states from (b)are shown over time in CBP-dTAGv1 Adj.P time course. p < 0.05. **E) F**) **G**) GSEA enrichment of T cell state signatures across CBP-dTAGv1 (6, 24, 48, 96h) and A485 (2, 8, 24, 32, 96h) time courses vs matched DMSO. Signatures grouped by source. Same as (e) and (f) for A485 and CBP degrader (PROTAC) at 96h.

**Fig. S4.**
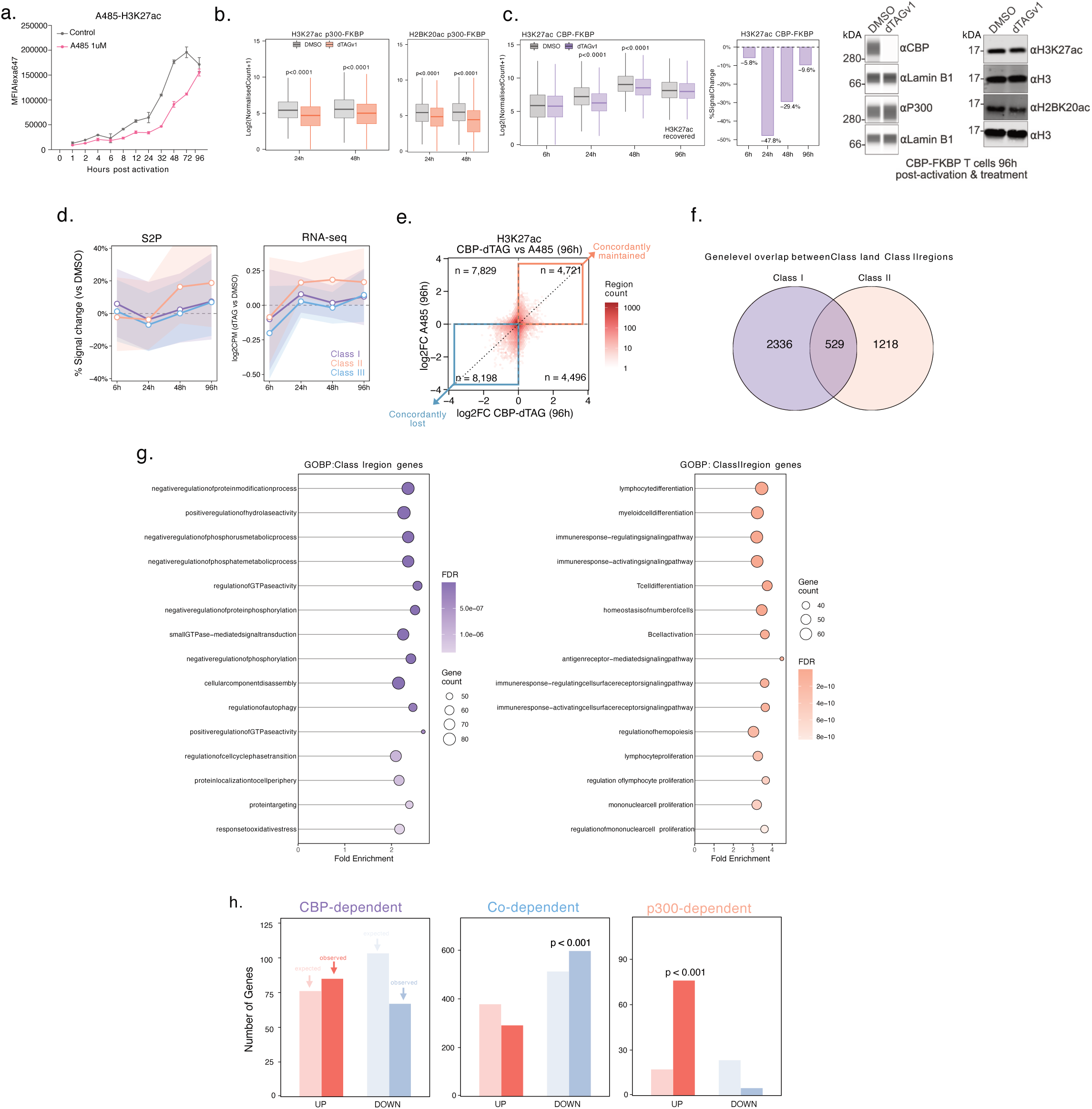
Characterisation of histone acetylation changes. **A)** Flow cytometry derived H3K27ac MFI curves (*n=3*). Mean ± SEM. **B)** CUT&TAG H3K27ac and H2BK20ac counts at 24h and 48h following p300 degradation (dTAGv1 vs DMSO). **C)** CUT&TAG H3K27ac counts at 6, 24, 48, and 96 h following CBP degradation (dTAGv1 vs DMSO). Bar charts show median percentage change vs DMSO. Wilcoxon signed-rank test on per-region medians, BH-corrected; adjusted P < 0.05 and |r| ≥ 0.3. Immunoassay (SimpleWesternTM) and immunoblot of lysates from CBP-FKBP CD8+ T cells activated and treated with DMSO or dTAGv1 (500nM), 96h; (right, representative of *n=3*). **D)** Pol2 S2P and RNA-seq kinetics (genes exclusive to each group) upon CBP degradation at the three defined region groups. Median % signal change vs DMSO per region (left) and median Δlog2CPM per gene assigned by nearest TSS (right). Shaded ribbons: IQR. **E)** Hexbin scatter of per region H3K27ac log2FC (ashr-shrunken) for CBP-dTAGv1 (CUT&TAG, *n=3*) versus A485 (ChIP-seq, *n=2*) at 96h. Colour intensity, log10 region density. Teal, lost; orange, maintained. Fishers exact test on responsive regions |log2FC| > 0.5 in at least one perturbation (n = 5,216; odds ratio=5.5; P < 2.2 x 10-16). **F)** p300-dependent and CBP-dependent regions annotated by ChIPseeker (TSS +/-2kb, mm10). closestNearest-TSS gene lists intersected. **G)** Enrichment of genes unique to each region class. Top 20 terms by FDR. **H)** Hypergeometric enrichment of overlap between H3K27ac chromatin subgroup genes and CBP-dTAGv1 48h DEGs. Nearest TSS expressed genes mutually exclusive to each set were assessed. Each gene set was tested against up- and downregulated genes (48h; padj <0.05; six tests in total, BH corrected). Bars show observed and expected (FDR< 0.05).

**Fig. S5.**
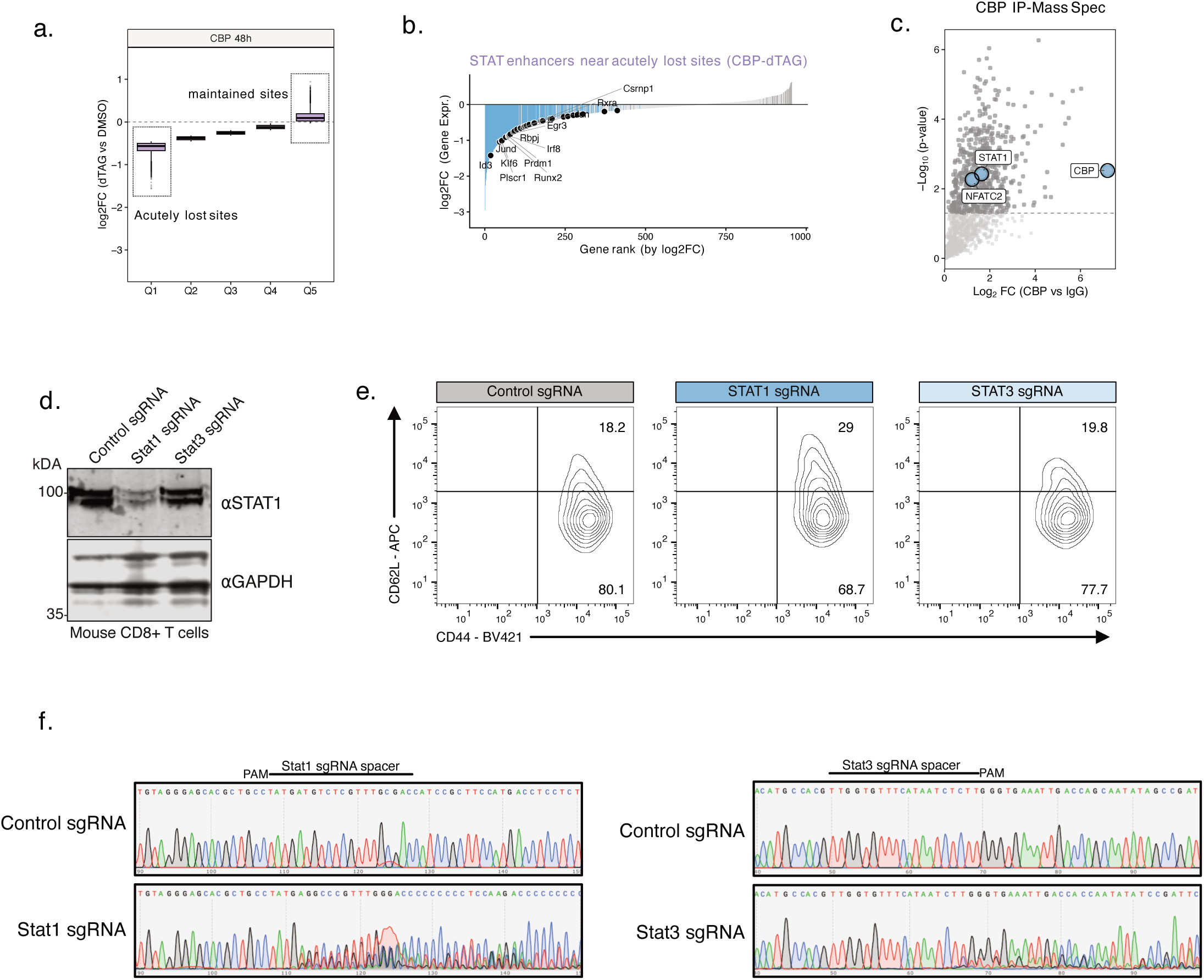
Stat1 depletion leads to an enrichment of stem-like T cells. **A)** H3K27ac regions ranked by ashr-shrunken log2FC (DESeq2, CBP-dTAGv1, 48h, *n=3*) and divided into quintiles (Q1, most depleted; Q5, least depleted). **B)** Waterfall plots of RNA-seq log2FC (48h) for genes near STAT motif-positive enhancers near acutely lost sites. Black dots, significantly downregulated TFs (adj.P < 0.05). **C)** CBP immunoprecipitation coupled with mass spectrometry in mouse CD8+ T cells (*n*=4). **D)** Immunoblots of mouse CD8+ T cell lysates after introduction of indicated sgRNA and Cas9. **E)** Representative flow cytometry plots for Figure 3j. **F)** Sequencing results at Stat1 (left) and Stat3 (right) loci.

**Fig. S6.**
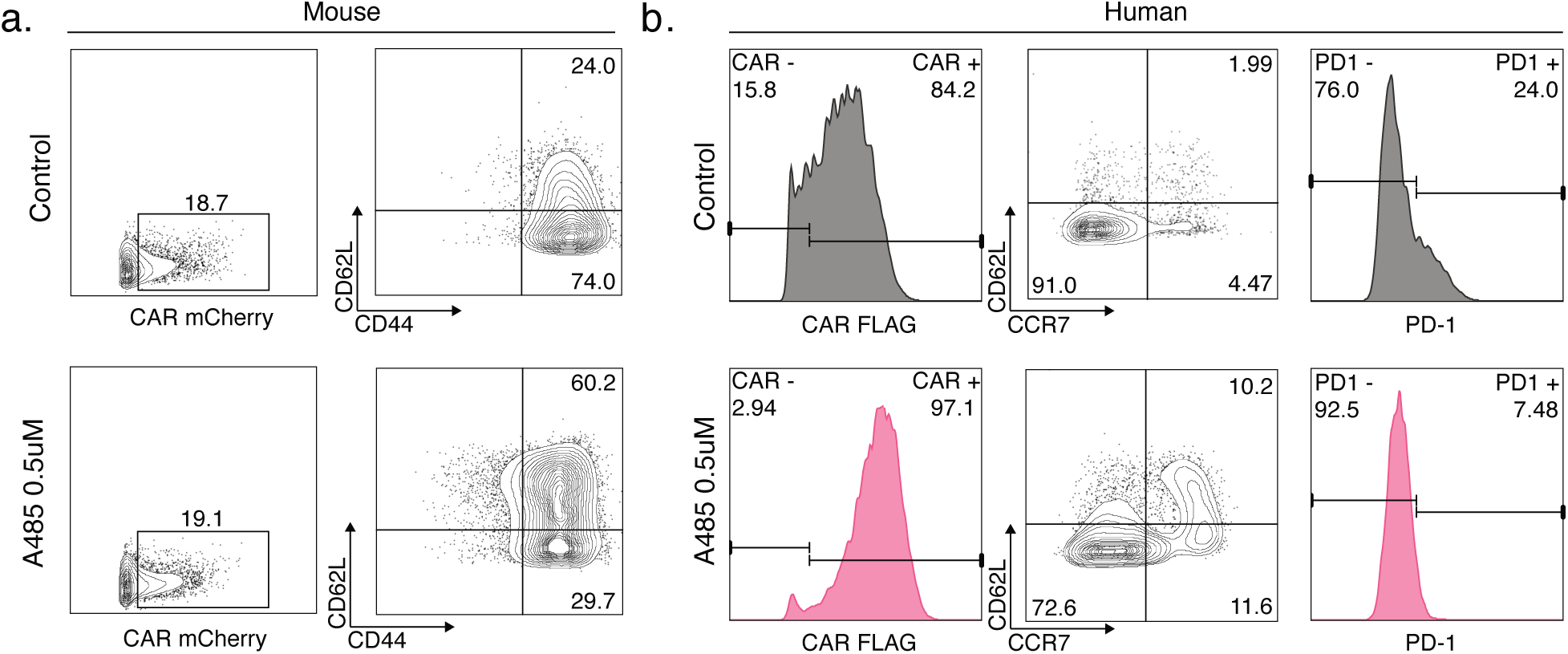
Flow cytometry data prior to adoptive transfer. **A)** Flow cytometry of anti-HER2 mouse aHERCAR (mCherry-tagged): CAR expression (left) and CD62L/CD44 (right) for untreated (top) and A485 pre-treated (bottom) CAR T cells. **B)** Flow cytometry of a human anti-LewisY CAR (Flag-tagged): CAR expression (left), CD62L/CCR7 gated on CD8+ CD45RO+ populations (middle) and PD-1 gated on CD8+CD45RO+ (right) for untreated (top) and A485 pre-treated (bottom) CAR T cells.

## Notes

### Competing Interest Statement

The Johnstone lab receives research funding from Pfizer, BMS, MycRx, Amgen and AstraZeneca. R.W.J. is a co-founder and shareholder of MycRx and receives consultancy payments. R.F. is a scientific lead and co-founder of Ternarx. All other authors declare they have no competing interests.

